# An energy-based model of transcript interactions reveals multiscale tissue architecture

**DOI:** 10.64898/2026.12.29.777394

**Authors:** Wonyl Choi, Ruben Dries

## Abstract

Tissue architecture is hierarchical, where transcripts are confined within cells, cells assemble into multicellular neighborhoods, and neighborhoods form functional structures. Spatial transcriptomics maps transcripts at subcellular resolution, but how organization at one scale gives rise to the next remains unclear. Current pipelines chain scale-specific methods, each with its own assumptions and tuning, leaving connections across the hierarchy imposed, not inferred. Here we present EMMA (Energy-based Model for Multiscale Analysis), a generative model of effective transcript interactions from which multiscale tissue architecture emerges across platforms without dataset-specific tuning. Cells correspond to coherent regions of a local correlation landscape, and effective interactions reveal organizational motifs such as immune exclusion and context-dependent remodeling of the tumor microenvironment. Representations from different samples relate via rotations, enabling multi-sample integration and suggesting a conserved geometry of effective interactions across tissues. Together, these results link molecular correlations to tissue architecture within a single and internally consistent framework.

## 1 Introduction

Spatial organization is a fundamental feature of living systems and essential for proper function and homeostasis at the cellular, tissue, and organismal levels. From metabolic zonation in the liver ^1^ to the formation of immune niches in tumors ^2^, tissues exhibit structured patterns that emerge from coordinated interactions across different length scales. Spatial transcriptomics (ST) now measures these patterns directly and provides a molecular-level view of tissue architecture by mapping gene expression at high resolution ^3^. Despite rapid advances in experimental technologies and expanding spatial datasets, the central question of how these spatially resolved molecular components collectively give rise to multicellular tissue organization remains open.

Existing ST analyses typically first extract statistical patterns, such as clusters, spatial gradients, and neighborhood compositions ^4^, which are only then interpreted in biological terms. While effective, this paradigm is fundamentally descriptive. Consequently, biological constituents such as cell types are defined operationally rather than derived from an explicit model of the underlying system, making interpretation observer-dependent and leaving the connection between molecular measurements and emergent tissue architecture indirect.

This limitation is exemplified by standard data pipelines, which fragment analysis into sequential steps (segmentation, transcript assignment, aggregation, clustering, and neighborhood analysis) executed by separate tools, accumulating biases across tasks. Because each single-task tool operates at a fixed scale with distinct normalizations and mathematical representations, outputs cannot be systematically related across scales or datasets ^5^, and scattered results are reconcilable only through post hoc synthesis. For instance, gene module discovery ^6–8^ and spatially variable gene detection ^9–11^ operate on predefined cells or spatial bins, which obscures continuous spatial variation and higher-order interactions. Methods that infer cell states and fates ^12–16^ demonstrate the value of energetic descriptions of cellular organization, but each addresses a single task (cell-state transitions in dissociated single-cell data or alignment of temporal snapshots), without providing data-driven, multiscale descriptions of spatial tissue architecture. Recent efforts move beyond strict spatial partitioning in two directions. Segmentation-free methods (SSAM, Sainsc) ^17,18^ reconstruct continuous expression landscapes, yet still require cell boundaries to resolve individual cell states and neighborhood effects. Probabilistic (Baysor, Bering) ^19,20^ and hybrid (Proseg) ^21^ models infer cell boundaries directly from transcript distributions, yet often prioritize heuristic optimization and address transcript assignment alone, requiring additional tools for further analysis.

In parallel, theoretical frameworks from physics and systems biology have long sought to describe how complex biological patterns emerge from local interactions, using reaction-diffusion systems ^22^, stochastic gene expression ^23^, spin systems ^24–27^, and multi-phase interfaces ^28^. These models show how macroscopic structure arises from microscopic rules, but they typically posit mechanisms a priori rather than infer them from ST data. These challenges call for a generative model that bridges theory and data analysis, with a representation shared across scales so that biological relationships can be quantified and interpreted directly from the representation.

Here we introduce an Energy-based Model for Multiscale Analysis (EMMA) for spatial transcriptomics, a framework that describes the spatial gene expression distribution with a system of interacting molecular states and infers effective interactions from spatial data. A defining advantage of this energy-based model is that it represents constituents across multiple biological scales (expressed genes, molecular contexts of individual transcripts, cells, cell types, and gene modules) in a single shared space, quantifying how they relate to each other, including their co-localization and exclusion. Consequently, tissue architecture is not imposed but derived from effective interactions between its biological constituents. Applying EMMA to datasets from diverse ST platforms, we show that transcript assignment, cell typing and marker gene discovery, and gene module identification and spatial mapping emerge as subcomponents of this model, replacing a chain of task-specific tools with a single run that yields comparable results without dataset-specific parameter tuning. The representation spaces recovered independently for individual datasets exhibit an invariant geometry and thus provide a basis for principled cross-dataset integration.

Our results demonstrate how spatial transcriptomics can be analyzed within a coherent and unified framework that closes the gap between theory and data analysis and infers the physical and biological rules governing spatial organization from data.

## 2 Results

### 2.1 An energy-based model derives multiscale tissue architecture from effective interactions

Biological functions within tissues are spatially structured. Transcript co-occurrence, quantified by pairwise correlations, reflects coordinated regulation and shared pathway or structural roles ^29^, revealing the underlying effective interactions governing tissue organization ^26,27^. Because transcriptional regulation is stochastic and local interactions are modulated by global tissue context, explaining how local molecular dependencies give rise to tissue architecture requires a probabilistic model that accounts for both local dependencies and global context.

To formalize this, we model spatial transcript expression as an energy-based system adapted from the *n*-vector spin-glass model ^24,25^. The model’s energy function, the Hamiltonian, describes the tissue’s molecular state by combining nearest-neighbor dependencies with a tissue-wide contextual effect (**Fig. 1a**, **Methods**). Specifically, expressed genes and tissue context are represented as *n*-dimensional unit vectors, whose inner products (cosine similarities) quantify effective interactions in terms of energetic favorability. Aligned gene vectors lower the energy and hence favor spatial co-occurrence, whereas anti-aligned vectors favor spatial separation (**Extended Data Fig. 1a**). Likewise, gene–tissue context inner products quantify global tissue-wide favorability. The coupling constants assigned to interacting transcript pairs summarize the spatial heterogeneity of molecular interactions arising from higher-order effects. To infer these parameters directly from measured transcript identities, we apply a mean-field approximation and factorize the joint many-body distribution into single-site probabilities of observing each gene at a given location. Matching these single-site distributions to empirical local gene compositions recovers the model parameters while embedding transcript contexts in the same vector space as genes (**Methods**).

**Fig. 1.**
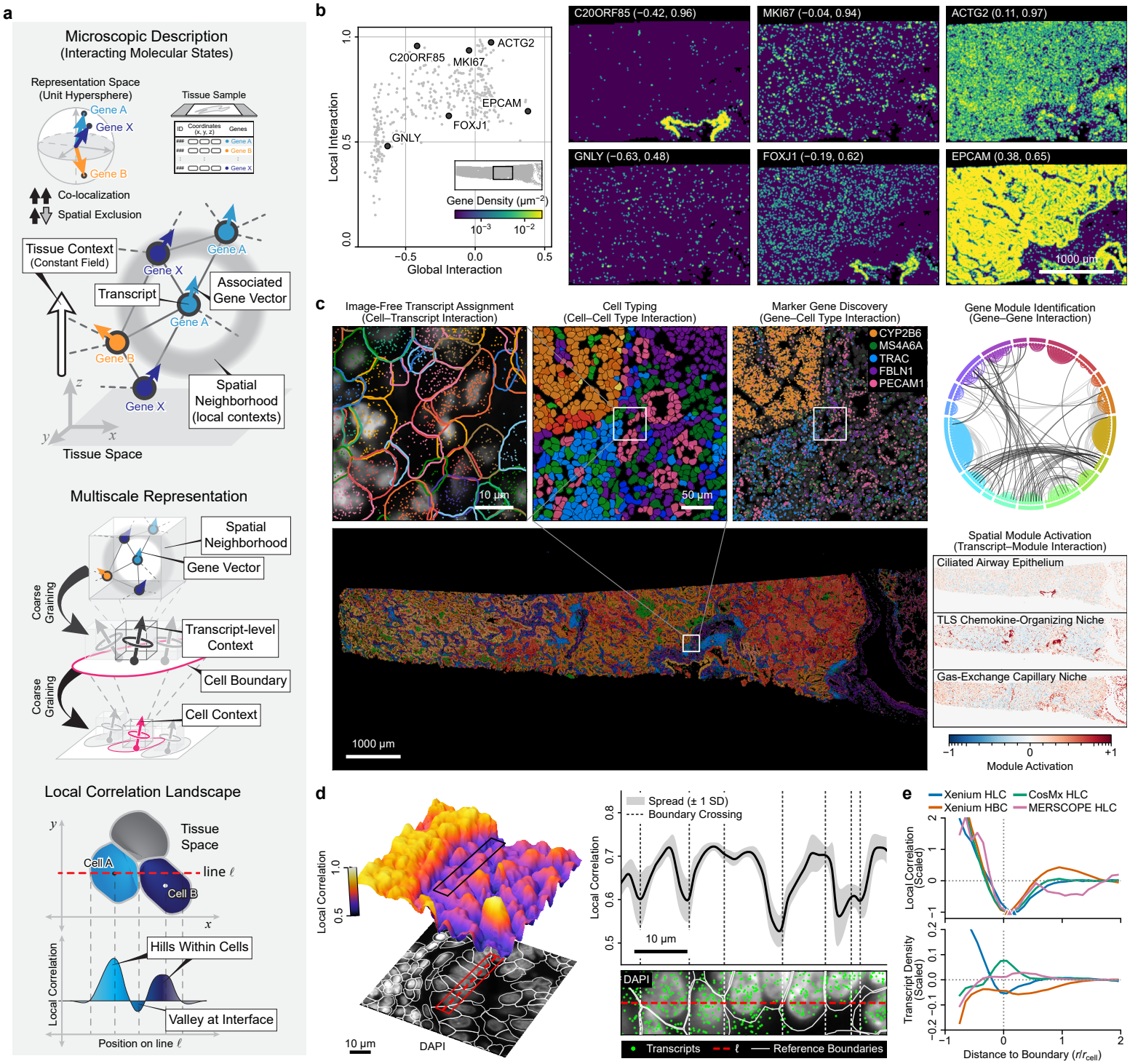
Overview of the Energy-based Model for Multiscale Analysis (EMMA) for spatial transcriptomics. **(a)** Schematic of the model. **Top (Microscopic Description):** genes and tissue context are represented as *n*-dimensional unit vectors (*representation space*). Each transcript’s expressed gene is governed by a microscopic Hamiltonian combining local nearest-neighbor transcript coupling (edges) and a global tissue context (white arrow). Alignments between adjacent gene vectors and between a gene vector and the tissue context, quantified by their inner products (*effective interactions*), measure the energetic favorability of co-occurrence (aligned, co-localization; anti-aligned, spatial exclusion) and of tissue-wide expression, respectively. **Middle (Multiscale Representation)**: a mean-field approximation summarizes the spatial neighborhood of a transcript as an effective field, its *context vector*. Hierarchical coarse-graining further aggregates localized transcript contexts within a spatial domain, such as a cell boundary, into the context of a larger structure (cell context, magenta), embedding biological constituents across scales within one shared representation space. **Bottom (Local Correlation Landscape)**: the *local correlation landscape*, the expected interaction between a transcript context and its neighborhood contexts, provides the geometry of cellular occupancy: along a line *ℓ* through two cells, hills within cells and a valley at their interface. **(b)** EMMA decomposes gene expression into global (tissue-wide favorability) and local (spatial confinement) interactions. Global (*x*-axis) versus local (*y*-axis) interactions of all 377 genes in the Xenium HLC panel (grey), with transcript density maps of six marked genes in the same window, each titled with its (global, local) interactions (**inset**: location of the window). High global interaction (e.g. EPCAM) reflects broad tissue-wide favorability, whereas negative global interaction (GNLY) indicates restricted abundance. High local interaction reflects sharp spatial confinement (C20ORF85) rather than diffuse spread (GNLY). (c) Single-run analysis results of the introduced model, EMMA, in Xenium HLC, each titled with its task and the interaction it uses (expanded in fig. 2–4 and **Supplementary Fig. 1**). **Image-free transcript assignment:** a zoomed-in inset of transcripts colored by assigned EMMA cell over DAPI and cell outlines at the inset’s median transcript depth (*±*1 *µ*m), as in Fig. 2a. **Cell typing:** EMMA cells colored by identified cell type clusters in the square window around the inset (boxed), itself boxed on the whole section (bottom left). **Marker gene discovery:** in the same square, expressed locations of marker genes identified by EMMA’s intrinsic method using gene–cell-type interaction, one per cell type, colored by the cell type, over cells in grey. **Gene module identification**: gene–gene interaction network of the 170 genes of 19 modules, as in Fig. 4a. **Spatial module activation**: activation maps (*−*1 to +1, symmetric log scale) of selected gene modules over the whole section. **(d)** The local correlation landscape around a 50 *µ*m line *ℓ* in Xenium HLC, smoothed for visualization **(Methods)**. **Left**: local correlation (height and color) in a square region centered on *ℓ*, over DAPI with reference cell boundaries (white), *ℓ* and a window in red. The window is outlined on the landscape in black. **Right:** top, local correlation along *ℓ* (black) with the kernel-weighted spread of transcript values within the window (grey, *±*1 s.d.) and the crossings of reference boundaries (dashed); bottom, DAPI image around the window along *ℓ* with transcripts (green) and reference boundaries (white). **(e)** Boundary-distance profiles of local correlation (**top**) and transcript density (**bottom**) around reference cells across four imaging datasets. Signed distance to the boundary is in units of cell radius *r*_cell_ (negative inside); curves show background-subtracted per-bin medians in units of each dataset’s valley depth (top) or transcript-density s.d. (bottom) (**Methods**). **Top**: local correlation declines consistently from the cell interior to a boundary minimum before recovering to background, with triangles marking minima just outside reference boundaries at +0.18 (Xenium HLC), +0.06 (Xenium HBC), +0.10 (CosMx HLC), and +0.10 *r*_cell_ (MERSCOPE HLC). **Bottom**: transcript density profiles diverge across datasets, reflecting dependence on platform, sample, or gene panel. Sampled cell counts are 16,224 (Xenium HLC), 16,770 (Xenium HBC), 10,026 (CosMx HLC), and 21,243 (MERSCOPE HLC).

This approach offers two primary benefits. First, the formulation connects the energetic description with spatial correlations via transcript-level context vectors. The effective interaction (inner product) between a transcript context and a gene quantifies local gene expression likelihood, and the interaction between adjacent transcript contexts approximates their spatial correlation. Second, the approach infers the tissue context vector within the same representation space and decomposes the single-site distribution into local and global interaction terms. These terms parameterize the spatial variation of gene expression in terms of energetic favorabilities and quantitatively separate localized concentrations and global tissue-wide promotion. In the Xenium Human Lung Cancer (HLC) dataset, for example, between two ciliated-airway markers, the broader expression of FOXJ1 (higher global, lower local interaction) reflects its role as an upstream ciliogenesis transcription factor, whereas the tighter confinement of C20ORF85 reflects its role as a late structural ciliary protein (**Fig. 1b**, **Extended Data Fig. 1b**).

The context vectors derived from the mean-field approximation extend naturally beyond the molecular scale. The model’s energy function (the Hamiltonian) legitimates this multiscale extension, as its functional form is preserved when aggregated over internally coherent domains, such as cells, in the spirit of block-spin coarse-graining ^30^ (**Fig. 1a**, **Methods**). This hierarchical coarse-graining embeds expressed genes, individual transcripts and their surroundings, cells, and higher-order constituents within the same representation space with the same probabilistic description. For instance, the context vector of a cell can be defined as the mean direction of the local context vectors of the transcripts contained within that cell, providing a representation of the cell’s overall molecular state and its interaction with the surrounding tissue context. Conversely, this allows for the probabilistic view that the transcript contexts are generated from the distribution defined by their originating cells’ properties. In the later sections, we demonstrate that this unified multiscale representation enables identification of cell type clusters, marker genes, gene modules, and module–cell-type relationships under a single model, each read from the interactions between two kinds of constituents (**Fig. 1c**, **Supplementary Figs. 1–5**).

Focusing on the interactions between transcripts and cells or their surroundings, we construct the local correlation landscape that captures the transcript coherence (**Fig. 1a**). Transcripts originating from the same cell are more likely to contribute to common biological functions, and hence their contexts are expected to align with those of their neighbors, yielding strong correlation. In contrast, those near cell boundaries or within the extracellular space are likely to display reduced correlation from intercellular mixing and background noise. Consequently, the local correlation landscape, which quantifies the local transcript coherence via the interaction between individual transcript contexts and their neighborhood aggregates, is expected to be elevated within cellular interiors and depressed near intercellular interfaces. Line profiles of the reconstructed landscape across adjacent cells in Xenium HLC reveal valleys that align with reference cell boundaries within 1 *µ*m (**Fig. 1d**).

To verify that the local correlation landscape behaves as a general spatial field of cellular occupancy, we evaluated its distribution relative to the vendor-provided reference cell boundaries across four imaging-based datasets spanning three platforms: Xenium HLC (10x Genomics; https://www.10xgenomics.com/datasets/preview-data-ffpe-human-lung-cancer-with-xenium-multimodal-cell-segmentation-1-standard), Xenium Human Breast Cancer (HBC) ^31^, CosMx HLC ^32^, and MERSCOPE HLC ^33^ (Vizgen; https://vizgen.com/data-release-program/). The reference boundaries come from the vendors’ staining-based segmentations, including multimodal (nuclear, interior RNA, and boundary stains) for Xenium HLC, nucleus expansion for Xenium HBC, and Cellpose ^34^ for CosMx HLC and MERSCOPE HLC.

Across all datasets, the local correlations display a consistent profile following the expected behavior (**Fig. 1e**). Local correlations peak in the cell interior (*r/r*_cell_ ≤ −0.65, with *r* the signed distance to the boundary and *r*_cell_ the effective cell radius) and decline toward the boundary, delineating the cellular interface as a valley (minima at +0.06 to +0.18 *r*_cell_) before recovering to background levels. In contrast, transcript densities vary depending on platforms, tissues, and gene panels. For example, the CosMx HLC density peaks near the boundary, reflecting panel- or dataset-specific peripheral localizations. The two Xenium datasets show distinct profiles despite sharing the same platform.

A faithful cellular occupancy field must also resolve individual cells as distinct local maxima (**Extended Data Fig. 1c**). Within sampled reference cell boundaries, the local correlation landscape places at least one local maximum in 56.0%–75.7% of cells (vs. 31.4%–57.3% for transcript density) and yields more single-peak cells (36.9%–49.7% vs. 27.4%–44.2%) in all datasets except Xenium HBC. The nucleus-expanded boundaries of Xenium HBC potentially include neighboring cells’ transcripts, consistent with its elevated fraction of multi-peak cells.

The radial distribution of correlations between transcript contexts further reflects this cellular organization, with a consistent pattern across datasets (**Extended Data Fig. 1d**, **Methods**). The correlation changes regime at the scale of a single cell, with a crossover *r_x_* at 8.0–9.4 *µ*m. Within this scale, the correlation decays exponentially as described by a two-state phase-field model with the effective domain diameter *r*_0_ (14.0–19.2 *µ*m; where the exponential trend reaches zero), then decays more slowly at larger distances, reflecting the tissue-wide long-range correlation.

Together, these results show that the local correlation landscape acts as a phase field of cellular occupancy, providing a platform-invariant and morphology-agnostic quantity for delineating individual cells.

### 2.2 A generative model assigns transcripts to cells across platforms without images or dataset-specific tuning

The geometry of the local correlation landscape reflects how transcripts are generated and transported. EMMA infers the most likely cellular origin of each transcript using this generative description (**Methods**). In this model, each transcript is generated at a peak of the landscape and undergoes a drift-diffusion process along the descending gradient toward its observed location. Based on this physical model, EMMA assigns transcripts to their cellular origins without dataset-specific tuning, staining images, or predefined cell boundaries.

Using a single parameter set (**Methods**), EMMA identifies cells even in regions with weak staining signals (**Fig. 2a** and **Extended Data Fig. 2**) across five datasets spanning both imaging-based (Xenium, CosMx, and MERSCOPE) and sequencing-based (Visium HD Human Colorectal Cancer, CRC ^35^) platforms with varying gene panels and three cancer types (lung, breast, and colorectal). EMMA resolves 3D cellular organization on imaging-based platforms, separating vertically stacked cells carrying distinct biological markers (**Fig. 2b**), and recovers more transcripts than the reference segmentations (**Fig. 2c**). Its cells are close in size (**Fig. 2d**) and in assignment (**Fig. 2e**) to the reference segmentations and at least as coherent in every dataset (**Fig. 2f** ). In addition, EMMA offers an image-assisted mode, which can start from externally provided cell labels or use them as an additional term in the assignment likelihood, complementing existing image-based segmentation algorithms (**Methods**). To quantitatively assess the accuracy and robustness of EMMA’s transcript assignments, we benchmarked the results on the four imaging-based datasets against their reference segmentations (Visium HD CRC lacks reference boundaries) and compared EMMA with two published methods, one image-free (Baysor ^19^) and the other image-assisted (Proseg ^21^), each run on three of the four datasets (Xenium HLC, Xenium HBC, and CosMx HLC) using a single parameter set (**Extended Data Table 1**).

**Fig. 2.**
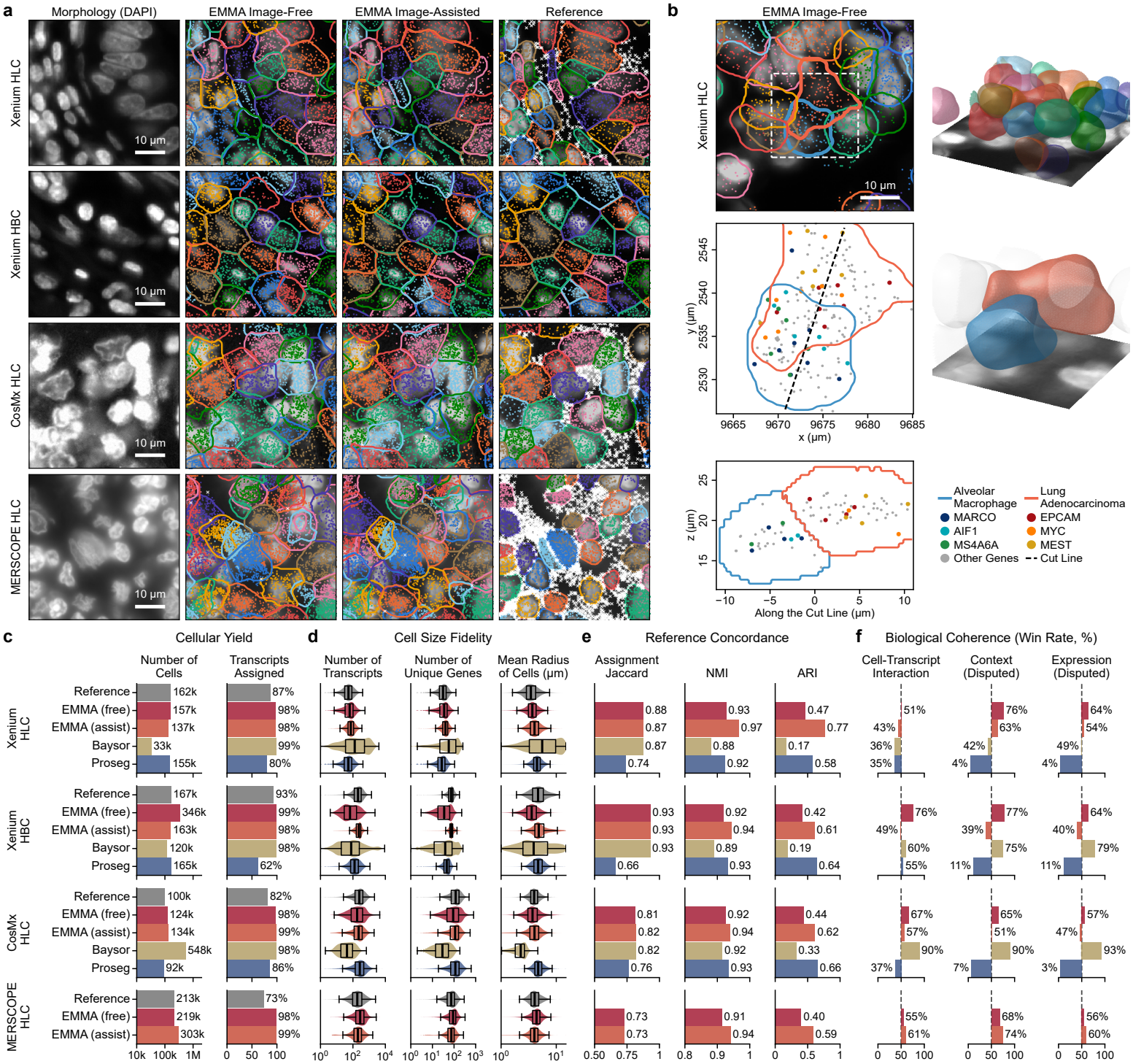
Benchmarking of EMMA image-free and image-assisted transcript assignment against platform reference segmentation, Baysor (image-free), and Proseg (image-assisted) across four datasets (Xenium HLC, Xenium HBC, CosMx HLC, and MERSCOPE HLC). MERSCOPE HLC lacks Baysor and Proseg runs. **(a)** Transcript assignment in a 50 *µ*m window across imaging datasets (rows), comparing DAPI morphology, image-free EMMA, image-assisted EMMA, and reference (vendor) segmentation (columns). Transcripts are colored by assigned cells (white crosses, unassigned) over DAPI with cell boundaries. EMMA outlines depict horizontal sections at the window’s median transcript depth (*±*1 *µ*m), whereas reference outlines show vendor polygons. Cell colors are matched to the image-free EMMA cells (see **Extended Data** Fig. 2). **(b)** Two EMMA cells in Xenium HLC overlapping in 2D but stacked in depth: an alveolar macrophage (blue) and a lung adenocarcinoma cell (red). **Top:** a window displaying transcripts colored by EMMA cells with boundaries (dashed box, inset) and 3D EMMA cells over DAPI (pair opaque). **Middle:** inset showing transcripts of the pair colored by top marker genes (macrophage: MARCO, AIF1, MS4A6A; carcinoma: EPCAM, MYC, MEST; other genes: grey) with a section line through both centers, alongside a 3D inset view (other cells translucent). **Bottom:** vertical section along the cut line (transcripts within 2 *µ*m) showing outlines of both cells. 3D surfaces denote each cell’s log-density-weighted transcript field smoothed with a Gaussian (1.5 *µ*m in *x* and *y*, 2 *µ*m in *z*) on a 0.5 *µ*m grid and cut at its 90% highest-density region, assigning each voxel to the cell with the highest field. (c) *Cellular yield* : number of cells identified and fraction of raw transcripts assigned. EMMA recovers a comparable or higher cell count than the reference in three of four datasets (image-free and assisted modes: Xenium HLC *−*3.1%, *−*15%; CosMx HLC +24%, +34%; MERSCOPE HLC +2.8%, +42%). In Xenium HBC, image-free EMMA identifies about twice as many cells (+107%), reflecting the tendency of the reference’s nucleus-expansion heuristics to inflate and merge cells. Simultaneously, EMMA assigns 97.8% to 98.8% of transcripts in every dataset, substantially exceeding the reference (73% to 93%) and Proseg (as low as 62%). Raw transcripts: Xenium HLC 12.1M; Xenium HBC 42.4M; CosMx HLC 37.1M; MERSCOPE HLC 78.4M. (d) *Cell size fidelity* : per-cell distributions of transcript count, unique gene count, and mean cell radius (log scale). Boxes show the median and interquartile range, with whiskers at 1.5*×* the interquartile range, over kernel-density violins. EMMA and Proseg cell sizes remain within a physically plausible range, in contrast to Baysor’s divergence. (e) *Reference concordance*: Jaccard index of assigned transcripts, and normalized mutual information (NMI) and adjusted Rand index (ARI) of cell labels. EMMA’s NMI consistently exceeds 0.9. Although Proseg reaches a higher ARI than image-free EMMA, its lower Jaccard overlap indicates that Proseg is evaluated on a smaller selected subset of transcripts rather than achieving broader agreement with the reference. (f) *Biological coherence*: win rates against the reference (dashed line, 50%, a tie). **Left:** win rate of cell–transcript interaction. Image-free mode EMMA exceeds the reference on every dataset (51–76%). **Middle and right:** win rate of disputed region coherence with the consensus of matched method–reference cell pairs (**Methods**), measured by context similarity (**middle**) and expression correlation (**right**). Image-free EMMA’s disputed transcripts align with the consensus in every dataset (56–77%), whereas Proseg’s diverge (3–11%).

Standard image-based segmentation discards transcripts outside strict geometric boundaries and retains only 73–93% of transcripts across the reference datasets. In contrast, EMMA assigns 97.8% or more of transcripts in both image-free and image-assisted modes (**Fig. 2c**), matching Baysor’s yield and exceeding Proseg’s (62–86%). EMMA also recovers cell counts comparable to or higher than the reference across three datasets in image-free mode (−3.1% to +24%), and the counts range from −15% to +42% in image-assisted mode. The exception is Xenium HBC, where image-free EMMA identifies about twice as many cells (346k vs. 167k). This reflects the tendency of the reference’s nucleus-expansion heuristics to artificially inflate and merge cells where nuclear staining is weak or in crowded regions.

To verify that higher yields and cell counts are not caused by over- or under-segmentation, we compared EMMA’s inferred cell sizes (transcripts, genes, and radius per cell; **Fig. 2d**) against the reference’s. EMMA shows close agreement with the reference in both modes (median Cohen’s |*d*| ≤ 0.26 over datasets), with the largest deviations in image-free Xenium HBC (up to 1.07) and image-assisted Xenium HLC (up to 0.51). This agreement indicates that EMMA’s higher yield reflects genuine recovery of unassigned transcripts rather than segmentation artifacts. Under fixed parameters, Baysor over- or under-segments depending on the dataset (median |*d*| = 1.43 to 1.61), reflecting sensitivity to scale misspecification, which compromises its high assignment rate. Proseg’s transcript and gene counts per cell are close to the reference except on Xenium HBC (|*d*| up to 1.13), whereas its cell radius shifts moderately (median |*d*| = 0.74).

When the assigned cell labels are directly compared, EMMA’s transcript assignment results align closely with the reference (**Fig. 2e**; normalized mutual information (NMI) 0.91–0.97, and adjusted Rand index (ARI) 0.40–0.47 in image-free and 0.59–0.77 in image-assisted mode), above Baysor (ARI 0.17–0.33). Proseg’s ARI (0.58–0.66) matches EMMA’s image-assisted mode, but its Jaccard index for assigned transcripts is lower (0.66–0.76 vs. 0.81–0.93 for EMMA and Baysor on the same datasets), indicating that Proseg’s high ARI is attributable to strictly selecting a confidently assignable subset of transcripts with a smaller intersection with the reference assignment, rather than broader concordance.

Assignment within predefined boundaries can also compromise cellular coherence. We measured each assignment method’s coherence via the win rate of the cell– transcript interaction against the reference, defined as the probability that a cell from an evaluated method exceeds a reference cell’s interaction value (**Fig. 2f** ). In image-free mode, EMMA achieves higher coherence than the reference in every dataset (51–76%), as in image-assisted mode on CosMx HLC (57%) and MERSCOPE HLC (61%), while remaining below or near the reference on the Xenium datasets (Xenium HLC: 43%; Xenium HBC: 49%). Proseg remains below or near the reference (35–55%), whereas Baysor varies with segmentation scale from 36% on Xenium HLC, where it under-segments, to 90% on CosMx HLC, where it fragments cells.

We further evaluated biological consistency by comparing transcripts assigned differently by a method and the reference for the same cell (disputed) against transcripts assigned identically by both (consensus). Specifically, we computed context cosine similarity and expression correlation between each method’s disputed transcripts and the consensus as *Z*-scores against random subsets of all disputed transcripts, reporting the fraction of cells outperforming the reference (*Z >* 0; **Fig. 2f** ; **Methods**). Disputed transcripts from image-free EMMA exceed reference coherence with the consensus in every dataset (context 65–77%, expression 56–64%). The image-assisted mode shows the same advantage except on Xenium HBC (39% and 40%) and in expression on CosMx HLC (47%), whereas Proseg’s disputed transcripts consistently diverge (3– 11%). Baysor’s align on Xenium HBC and CosMx HLC (75–93%), partly due to the fragmentation, and diverge on Xenium HLC (42–49%), where under-segmentation dilutes the cellular coherence.

Collectively, image-free EMMA is the only method with high transcript yield, consistent cell sizes, and coherence at or above the reference in every dataset. Image-assisted EMMA remains closest to the reference segmentation (achieving the highest NMI in every dataset, 0.94–0.97) while recovering transcripts discarded by fixed boundaries (97.8% or more assigned) at or near the reference’s coherence (win rates 43–61%), thereby complementing image-based segmentation. Proseg achieves strong reference concordance by excluding transcripts at the expense of cellular coherence, whereas Baysor exhibits dataset-dependent over- and under-segmentation artifacts under fixed parameters, as previously reported ^19,21^.

### 2.3 The unified multiscale representation uncovers cellular identities and spatial organization

Within the multiscale representation, cell contexts derived from transcript assignment share the same space and follow the same probabilistic formulation as gene vectors and transcript contexts. Consequently, we model cell contexts as a mixture of von Mises-Fisher (vMF) distributions (**Methods**), which provides direct biological interpretations. Each mixture component corresponds to a distinct cell-type cluster, enabling cluster identification without auxiliary clustering algorithms. For each component, the mean direction defines the canonical cell-type signature, while the concentration parameter quantifies phenotypic stability or plasticity. Because these signatures also lie in the same space, cell-type–gene interactions quantify each gene’s contribution to a cluster’s functional identity. As a result, these interactions enable intrinsic marker gene discovery, supporting downstream cluster annotation (**Methods**, **Supplementary Table 1**).

Across the five datasets, the integrated approach of EMMA resolves all major lineages and cell-type compositions, with UMAP ^36^ visualization of cell context vectors exhibiting well-separated clusters of distinct lineages (**Fig. 3a**, **Supplementary Figs. 1–5**). The spatial cell-type maps, with annotations based on the discovered marker genes, reveal diverse compositional variations. The MERSCOPE HLC presents a tumor-replaced tissue dominated by malignant cells (77.9%) with a severely compressed immune compartment (8.7%). The CosMx HLC presents another extreme of a heavily immune-infiltrated tumor (47.3% combined myeloid and lymphoid cells) where the immune compartments are further resolved into B cells, mast cells, and neutrophil subpopulations. The Xenium HLC and the Visium HD CRC exhibit mixed tumor–normal architectures diverging in their non-malignant components, the Xenium HLC retaining residual normal epithelium (25.6%) and the Visium HD CRC dominated by stroma (32.5%). The Xenium HBC shows an invasive, desmoplasia-dominated microenvironment (45.9% stromal cells), consistent with the previously reported tissue structure ^31^.

**Fig. 3.**
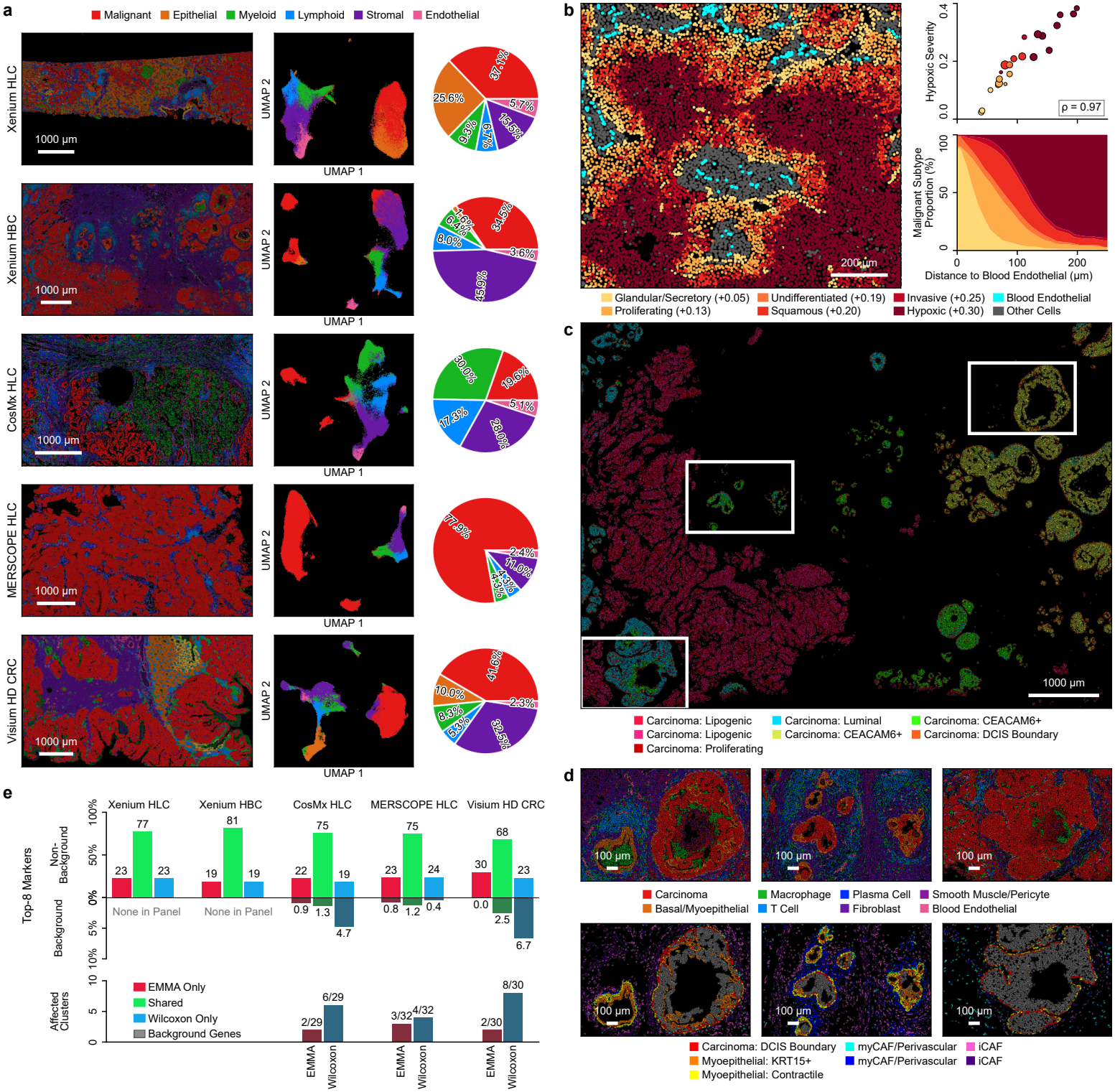
EMMA resolves tissue organization and cell-type composition across platforms while delineating microenvironmental gradients and intratumoral heterogeneity. **(a)** Cell-type maps, UMAP visualizations of cell context vectors, and major lineage composition pie charts across five cancer datasets spanning four platforms, colored by 6 major lineages (Malignant, Epithelial, Myeloid, Lymphoid, Stromal, Endothelial). Despite compositional differences, all five tissues share recurring microenvironment motifs, including a perivascular niche pairing endothelial cells with smooth muscle or fibroblasts, a coordinated immune hub linking macrophages, T cells, and plasma cells, and immune exclusion from the malignant core (see **Supplementary Figs. 1–5**). **(b)** Layered gradient of hypoxic severity in MERSCOPE HLC (**Methods**), ordering the six malignant subtypes (22 clusters) as Glandular/Secretory, Proliferating, Undifferentiated, Squamous, Invasive, and Hypoxic. **Left:** representative window showing malignant cells colored by subtype, blood endothelial cells in cyan, and other cells in grey. **Right, top:** cluster severity against the median distance of the cluster’s cells to the nearest blood endothelial cell. Each cluster is represented by a marker colored by its type and with area proportional to the number of cells. (Spearman *ρ* = 0.97). **Right, bottom:** whole-section subtype proportions among malignant cells versus distance to the nearest blood endothelial cell. The key lists each subtype’s severity. **(c)** Tissue-space map of Xenium HBC colored by malignant subtype, resolving four spatially distinct malignant domains. The invasive group forms a single nest combining Lipogenic and Proliferating subtypes, whereas the DCIS-associated group forms three separate nests, comprising one Luminal and two independent CEACAM6+ populations, each bordered by the DCIS Boundary subtype. White boxes indicate the three DCIS nests magnified in **(d)**. **(d)** Magnified views of the three DCIS tumor cores boxed in **(c)**. **Top:** cell-type map of each subregion, showing T cells confined to the outermost periphery and blood endothelium filling interstitial spaces within and between fibroblast layers. **Bottom:** the same subregions recolored to highlight a shared concentric architecture radiating outward from the malignant core (grey), consisting of a transitional DCIS Boundary layer, two myoepithelial subtypes (KRT15+ and contractile), myCAF/perivascular, and iCAF layers. **(e)** Comparison of EMMA’s top-8 marker genes per cluster against the Wilcoxon rank-sum test across datasets. **Top:** per-cluster mean share of top-8 genes identified by EMMA only (red), both methods (green), or Wilcoxon only (blue), plotting non-background genes upward (%) and background genes (mitochondrial, ribosomal, housekeeping, and ambient genes) downward on a zoomed axis (zero background genes in the Xenium HLC and Xenium HBC panels). **Bottom:** number of clusters per method whose top-8 marker list contains at least one background gene (affected out of total clusters).

EMMA’s probabilistic clustering further reveals the intratumoral heterogeneity within each sample, identifying malignant subpopulations and their distinct spatial occupancy. In the MERSCOPE HLC, EMMA partitions the malignant compartment into glandular/secretory, proliferating, undifferentiated, squamous, invasive, and hypoxic subpopulations that arrange into a layered gradient of hypoxic severity (**Fig. 3b**). We define a cluster’s hypoxic severity as the mean interaction of its cell-type signature with eight hypoxia-response genes that the eight hypoxic clusters most widely share among their markers (**Methods**). The severity of a cluster rises with the median distance of its member cells to the nearest blood endothelial cell (Spearman *ρ* = 0.97). Glandular/secretory cells make up 69% of the malignant cells within 25 *µ*m of a blood endothelial cell, and hypoxic cells 82% beyond 150 *µ*m.

In the Xenium HBC, despite high overall expression similarity across malignant states (median pairwise correlation *r* ≈ 0.90), EMMA resolves their subtle transcriptional differences and separates them into three invasive and four ductal carcinoma in situ (DCIS) subpopulations that together occupy four discrete spatial domains (**Fig. 3c**). The invasive group, comprising two Lipogenic and one Proliferating subtypes, expresses lipogenic (FASN) and cell-cycle (TOP2A, MKI67) programs and localizes to a single invasive nest. In contrast, the DCIS-associated group, consisting of Luminal, two CEACAM6+, and transitional DCIS Boundary subpopulations, retains luminal differentiation markers (FOXA1, GATA3).

Across the tissue, these DCIS subpopulations partition into three separate luminal/CEACAM6+ nests, each outlined by the DCIS Boundary subpopulation along a deteriorating myoepithelial border (**Fig. 3d**). Each DCIS lesion exhibits a concentric, layered structure extending outward from the malignant core through the transitional DCIS Boundary population, two myoepithelial subtypes, myofibroblastic CAFs (myCAFs), and inflammatory CAFs (iCAFs). This architecture excludes T cells to the outer periphery, while blood endothelium occupies the interstitial spaces within and between the myCAF and iCAF layers. Although all three cores preserve this layer order, stromal and immune layer thicknesses vary across cores according to the surrounding malignant subtype. Collectively, these results demonstrate EMMA’s capacity to identify cell types and reconstruct spatial tissue architecture without relying on external references or spatial priors.

EMMA’s intrinsic marker gene discovery generalizes over different measurement platforms and varying gene panel choices (**Fig. 3e**, **Supplementary Figs. 1h–5h**). To demonstrate this, we compared EMMA’s top-8 genes identified per cluster against the Wilcoxon rank-sum test, the standard baseline method utilized across major single-cell and spatial transcriptomic platforms ^37–39^. Across all five datasets, EMMA showed strong concordance with the Wilcoxon test, sharing 70–81% of the top-8 per-cluster marker genes. Moreover, EMMA’s marker gene discovery shows better resistance to the per-cluster contamination from ubiquitously expressed background genes, such as mitochondrial, ribosomal, housekeeping, and ambient genes (**Methods**). This advantage is highlighted on the Visium HD CRC whole-transcriptome panel (18,069 genes), where naive raw-abundance ranking places background genes in the top-8 lists of all 30 clusters (**Supplementary Fig. 5h**). In contrast, EMMA substantially downweights these background genes, which reach its top-8 lists in only 2 of 30 clusters (mean 2.5% per cluster), against 8 clusters for the Wilcoxon test (9.2%), including one cluster whose top-8 markers are all background genes. Similarly, on the CosMx HLC, they reach the top-8 lists in 2 of 29 clusters for EMMA (2.2%) and 6 for the Wilcoxon test (6.0%).

### 2.4 Gene-level interactions resolve functional modules and niche-dependent cellular states

A defining advantage of EMMA’s energy-based model is that it embeds biological constituents across multiple scales within a single, shared representation space. These embeddings encode biological relationships as geometric structure. At the molecular level, as shown earlier (e.g., **Extended Data Fig. 1a**), the gene vectors preserve the spatial co-occurrence and exclusion patterns in their effective interactions, exhibiting a modular organization. Because gene vectors follow the same probability distribution as cellular contexts, gene modules can be resolved using the same vMF mixture model without supervision or prior cell type information (**Methods**).

In the Xenium HLC dataset, the model identifies 19 modules comprising 170 genes that capture the main interaction structure (**Fig. 4a**). Among the strongest 5% of gene pairs (interaction ≥ 0.73), 79% fall within a single module, whereas within-module pairs make up only 6% of all 14,365 pairs. Each module’s constituent genes resolve coherent biological states spanning single-lineage identities, functional-subtype gradients, and multicellular niches (**Supplementary Table 2**).

**Fig. 4.**
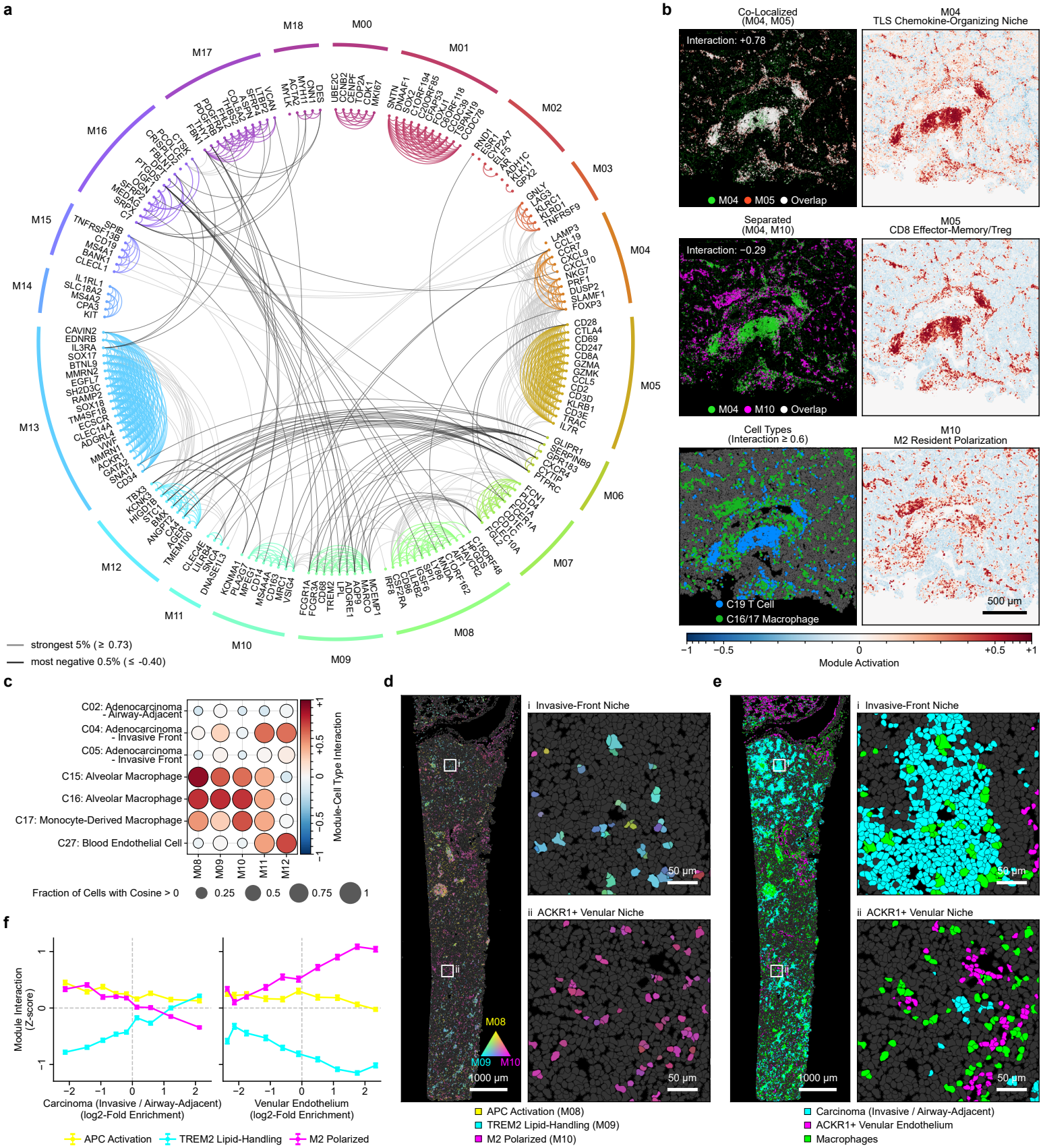
Gene-level interactions resolve functional modules and niche-dependent cellular states in Xenium HLC while identifying tertiary lymphoid structure (TLS) and organized-immunity modules across datasets. **(a)** Gene–gene interactions across 170 genes of 19 modules in the Xenium HLC panel arranged clockwise from top (M00 to M18). Curves link the strongest 5% of gene pairs (interaction *≥* 0.73; module-colored within modules, light grey between modules) and the most negative 0.5% (interaction *≤ −*0.40; dark grey). **(b)** Spatial relationships in gene vectors carry over to modules and align with cell-type distributions in the Xenium HLC TLS core (2 mm window), showing spatial activation (module interaction with local transcript contexts) and associated clusters for M04 (TLS Chemokine-Organizing Niche), M05 (CD8 Effector-Memory/Treg), and M10 (M2 Resident Polarization). **Top left and center:** positive activation shown as brightness for M04 (green) and M05 (red), and for M04 (green) and M10 (magenta), with overlap in white (brightness set by the lower value). M04 interacts positively with M05 (colocalized) and negatively with M10 (spatially separated). **Top right:** image-free EMMA cells from types interacting at least 0.6 with M04, M05, or M10, comprising C19 T Cell (blue; M04: +0.69, M05: +0.76) alongside C16 Alveolar Macrophage and C17 Monocyte-derived Macrophage (green; M10: +0.72 and +0.64), with other cells in grey, reflecting spatial activation patterns of corresponding modules. **Bottom:** full-scale activation maps (*−*1 to 1, symmetric log scale) for M04, M05, and M10. **(c)** Module–cell-type interactions (color) and fraction of cells with positive module interaction (dot size), shown for modules in **(d)** and **(f)** (M08 Myeloid APC Activation Core, M09 TREM2 Alveolar Lipid-Handling, M10 M2 Resident Polarization, M11 Capillary Macrophage Influx, and M12 Gas-Exchange Capillary Niche) and recruitment-site cell types or macrophages (full matrices in **Supplementary Fig. 1e**). **(d)** Activation states of the 10,902 macrophages interacting positively with M11 (C15–C17; **Methods**) across the whole section with insets of (i) an invasive-front niche and (ii) an ACKR1+ venular niche. Cells are colored by normalized cosine similarity to M08 Myeloid APC Activation Core (yellow), M09 TREM2 Alveolar Lipid-Handling (cyan), and M10 M2 Resident Polarization (magenta), with intermediate colors marking mixed states. C15 and C16 Alveolar Macrophages occupy distinct continuum positions (M08 similarity, C15: 0.89, C16: 0.73; C15 skews toward activation whereas C16 blends all three programs evenly), while C17 Monocyte-derived Macrophages occupy a third position (M10: 0.64, exceeding M08 and M09). **(e)** Recruitment sites across the same section and insets, showing carcinoma (C02 Adenocarcinoma Airway-Adjacent, C04 and C05 Adenocarcinoma Invasive Front; cyan), ACKR1+ venular endothelium (C27 Blood Endothelial Cell; magenta), and macrophages (lime), selected by M11 interaction. M09 and M10 polarization closely tracks neighborhood cell types. **(f)** States of 10,902 macrophages (*z*-scored interactions with M08–M10) averaged over 11 quantile bins of local carcinoma (**left**, *n* =9,736) or venular endothelium (**right**, *n* =5,307) enrichment (log_2_-fold, 256 nearest neighbors; **Methods**); error bars, s.e.m. Spearman correlations with site enrichment (carcinoma; venular endothelium) are *ρ* = +0.34 (*P* = 4 *×* 10*^−^*^264^) and *ρ* = *−*0.23 (*P* = 1 *×* 10*^−^*^65^) for M09 TREM2 Lipid-Handling, *ρ* = *−*0.24 (*P* = 9 *×* 10*^−^*^125^) and *ρ* = +0.32 (*P* = 5 *×* 10*^−^*^124^) for M10 M2 Polarized, and *ρ* = *−*0.06 (*P* = 3 *×* 10*^−^*^9^) and *ρ* = *−*0.07 (*P* = 2 *×* 10*^−^*^7^) for M08 APC Activation.

Module–transcript interactions map the activation of each module across the tissue (**Supplementary Figs. 1g–5g**), and module–cell-type interactions identify the cell types each module engages (**Supplementary Figs. 1e–5e**), connecting molecular co-expression programs to cellular tissue architecture. Through these interactions, the spatial relationships preserved in the gene vectors carry over to the modules and align with the cell-type distributions (**Fig. 4b**). In the tertiary lymphoid structure (TLS) of the Xenium HLC dataset, the TLS Chemokine-Organizing Niche (M04) and CD8 Effector-Memory/Treg (M05) modules co-localize (module–module interaction +0.78) and both engage T cells (C19 T Cell: +0.69 and +0.76), whereas the M2 Resident Polarization module (M10) is excluded from the TLS core (M04: −0.29) and engages the macrophages (C16 Alveolar Macrophage: +0.72; C17 Monocyte-derived Macrophage: +0.64) surrounding the core.

**Fig. 5.**
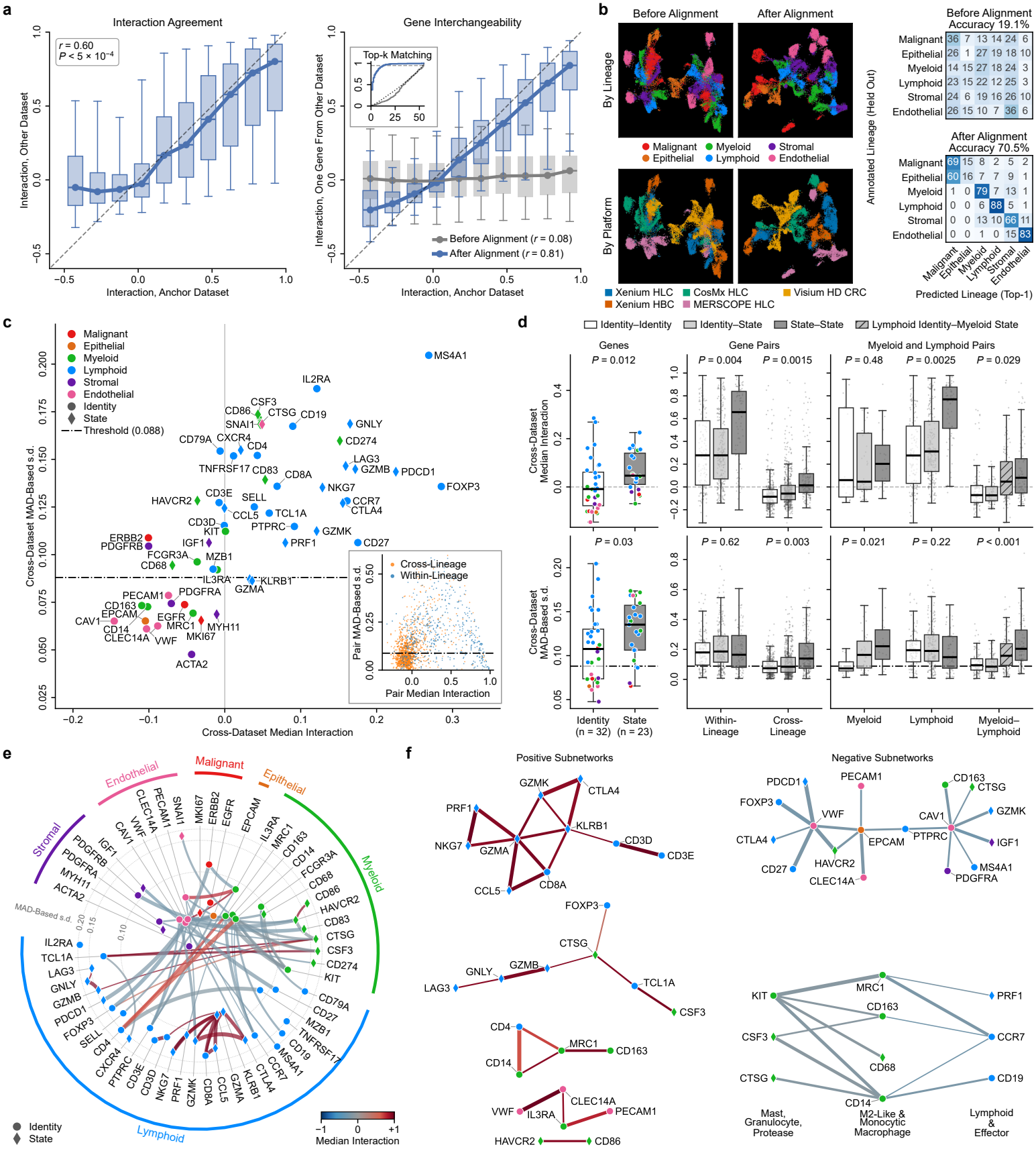
Conserved geometry of the multiscale representation disentangles constitutive and context-dependent tissue architecture across five datasets spanning three cancer types and both imaging- and sequencing-based platforms. **(a)** Conservation of gene–gene interactions across datasets (55 shared genes; **Methods**). Left: *Interaction Agreement*, each gene pair’s interaction in one dataset (anchor) against another, without alignment (10 dataset pairs, 14,850 points; *r*= 0.60, permutation *P <* 5 *×* 10*^−^*^4^). Right: *Gene Interchangeability*, anchor-dataset interaction against the interaction with one gene vector taken from the other dataset (20 ordered dataset pairs), before (grey; *r* = 0.08) and after (blue; *r* = 0.81) alignment. Binned pairs show connected medians, interquartile ranges (boxes), 5th to 95th percentiles (whiskers), and identity (dashed line). Inset: *Top-k Matching*, the fraction of gene vectors whose own gene ranks within the top *k* of 55 candidates, before (grey) and after (blue) alignment and under a permutation null (dotted); 95% of genes (dashed line) match within *k* = 13 after alignment versus *k* = 55 before. **(b)** Cell contexts before and after alignment (22,400 cells, 800 per lineage per dataset; Epithelial absent in CosMx HLC and MERSCOPE HLC). **Left:** joint UMAP before (left) and after (right) alignment, colored by lineage (**top**) and platform (**bottom**). **Right:** leave-one-dataset-out nearest-neighbor lineage transfer before (**top**) and after (**bottom**) alignment; rows show the percentage of each annotated lineage assigned to each predicted lineage. Pooled accuracy rises from 19.1% to 70.5% (composition-matched chance, 17.0%; binomial *P <* 10^−300^). Per-lineage accuracies span 66–88%, except for Epithelial, of which 60% is assigned to Malignant, consistent with the epithelial origin of the carcinomas. **(c)** Cross-dataset stability of each gene’s interactions: median interaction against MAD-based s.d., colored by lineage (identity genes: circles; state genes: diamonds), with the stability threshold (dash-dot line, s.d. = 0.088; 15 of 55 genes below it). **Inset:** the same for the 1,485 gene pairs, within-lineage (blue) and cross-lineage (orange). **(d)** Interactions by gene role, showing median interaction (**top row**) and MAD-based s.d. (**bottom row**). **Left:** identity (*n* = 32) versus state genes (*n* = 23), colored by lineage (two-sided Mann–Whitney *P* ). **Middle:** within- versus cross-lineage gene pairs. **Right:** pairs within Myeloid, within Lymphoid, and between Myeloid and Lymphoid, with the identity–state pairs between the two split by the lineage of the state gene (lymphoid identity–myeloid state: hatched). Pairs are stratified by role and shown as faint dots behind the boxes (*P* , state–state versus identity–identity, gene-label permutation test). Boxes show the median and interquartile range, whiskers span 1.5*×* the interquartile range, the dashed line marks zero, and the dash-dot line the stability threshold. **(e)** The 73 stable pairs with extreme interactions (28 positive) among the 55 genes, arranged on a circle by lineage at radii set by MAD-based s.d. (hyperbolic scale; dotted rings at 0.10, 0.15, and 0.20). Hyperbolic geodesic arcs are colored by median interaction and sized by stability. **(f)** Subnetworks of the 73 stable gene pairs. **Left:** positive subnetworks, showing 28 stable positive pairs in five groups across within-lineage programs and cross-lineage colocalization interfaces, colored and sized as in **(e)**: from top to bottom, a cytotoxic lymphocyte group; a myeloid and protease inflammatory subnetwork centered on CTSG, bridging a lymphoid and regulatory chain (CSF3, TCL1A, CTSG, FOXP3) and a cytolytic and exhaustion chain (CTSG, GZMB, GNLY, LAG3); an M2-like macrophage group; a vascular and angiogenic group; and a CD86 and HAVCR2 immunoregulatory interface. **Right:** selected parts of negative subnetworks, capturing spatial segregation across tissue boundaries and mutually exclusive immune niches. Full negative subnetworks are shown in **Extended Data** Fig. 4. **Top:** negative hub structures around CAV1 (7 partners) and VWF (6) with EPCAM (5) separate vascular and epithelial domains from immune and stromal genes and from each other. **Bottom:** three-layer segregation of M2-like and monocytic macrophage markers (CD163, MRC1, CD14, CD68) from mast, granulocytic and protease (KIT, CSF3, CTSG), and lymphoid-follicle and effector (PRF1, CCR7, CD19) programs. Note that CTSG and CSF3 also appear in the positive inflammatory subnetwork.

This correspondence generalizes across datasets. A TLS or organized-immunity module was recovered in the other four datasets, engaging matching lymphoid populations (module–cell-type interactions +0.62–+0.89; **Extended Data Fig. 3**). Given that modules are identified without prior cellular identities, their concordance with the separately derived cell-type atlas across all five datasets demonstrates that the recovered modules reflect the biological organization of the tissue.

Beyond this spatial concordance, the module–module and module–cell-type interactions resolve functional relationships in finer detail. In the Xenium HLC dataset, the macrophage activation state modules (M08–M10) and vascular niche modules (M11–M13) form two separate groups, while the Capillary Macrophage Influx module (M11) bridges these two compartments (**Supplementary Fig. 1e**). Although its constituent genes (LILRB4, CLEC4E, DNASE1L3, SNCA) indicate macrophage or myeloid involvement, M11 positively interacts with the Gas-Exchange Capillary Niche module (M12: +0.66), suggesting spatial coupling between macrophage recruitment and capillary-associated vasculature. At the module–cell-type level (**Fig. 4c**), M11 exhibits relatively strong interactions with an invasive front subcluster (C04: +0.56) and an ACKR1+ venular endothelial subtype (C27: +0.41), consistent with the established role of ACKR1 in leukocyte adhesion and transmigration at postcapillary venules ^40^.

In parallel, M11 positively interacts with three macrophage subpopulations (C15– C17: +0.36 to +0.38), identifying these populations as the targets of the M11-mediated recruitment (**Fig. 4c**). Analysis of module–cell-type interactions further resolves an activation state continuum across these macrophage subpopulations invisible to cell-type annotation alone. One subpopulation of Alveolar Macrophages (C15) polarizes toward the Myeloid APC Activation Core module (M08: +0.89), and the Monocyte-derived Macrophages (C17) skew toward M2 Resident Polarization (M10: +0.64). Another Alveolar Macrophage subpopulation (C16) exhibits a uniform mixture of three states (M08: +0.73; M09 TREM2 Alveolar Lipid-Handling: +0.74; M10: +0.72). Mapping these activation states against the cell types positively interacting with M11 suggests that macrophage polarizations track the microenvironments of their recruitment sites (**Fig. 4d, e**). The Lipid-Handling (M09) and M2-Polarization (M10) states align with the invasive-front and ACKR1+ venular niches, respectively, reflecting the cellular composition of their microenvironments. Spatial enrichment analysis highlights this state polarization (**Fig. 4f**, **Methods**). Engagement with the Lipid-Handling state (M09) increases with invasive-front carcinoma enrichment (Spearman *ρ* = +0.34) and decreases with ACKR1+ endothelial enrichment (*ρ* = −0.23), whereas the M2-Polarization state (M10) shows the opposite trend (*ρ* = −0.24 and +0.32, respectively). The APC Activation state (M08) shows no site preference (*ρ* = −0.06 and −0.07).

Collectively, the gene-level interaction analysis recovers the spatially driven macrophage state gradients, differentiating toward a lipid-handling state near the invasive tumor front and an M2-polarized state near the vasculature. Rediscovering this phenotypic polarization highlights that the geometric structure of EMMA’s multiscale representation resolves tissue architecture without dedicated, task-specific machinery or external biological priors.

### 2.5 Cross-platform integration through conserved gene–gene interactions separates constitutive from context-dependent tissue architecture

The previous analyses established how the geometric structure of the unified representation space resolves multiscale tissue architecture within individual datasets. We now demonstrate that the geometry of effective interactions is conserved across tissue samples despite differences in measurement platforms and cancer types. This conserved geometry is directly observed by comparing pairwise interactions of the 55 genes shared across all five datasets, computed independently within each dataset (**Fig. 5a**). Across all ten dataset pairs, gene–gene interaction values show strong agreement (pooled Pearson *r* = 0.60, permutation *P <* 5×10*^−^*^4^; mean over dataset pairs *r* = 0.62±0.07), indicating substantial structural conservation across different datasets.

Because the energetic terms depend solely on inner products of unit vectors, independently inferred spaces are expected to be aligned via rigid rotation, preserving all interactions and vector geometries. The rotations are estimated exclusively from gene vectors, using the genes that each dataset pair shares (**Methods**). After alignment, the gene vectors from different datasets become interchangeable, and a pair’s interaction computed with one gene vector taken from another dataset reproduces its within-dataset value (*r* = 0.81, against 0.08 before alignment). Each gene’s cross-dataset counterparts become its nearest neighbors (95% of them within the top 13 of 55 candidates, against all 55 before alignment; **Fig. 5a**, inset). The same-gene cosine similarity rises from 0.01 ± 0.07 to 0.71 ± 0.14.

The rotations obtained from the gene vectors also align the cell contexts, extending this invariance to the cellular scale. After alignment, cells of the same lineage converge onto shared neighborhoods across datasets (**Fig. 5b**), and cross-dataset nearest-neighbor (top-1) label transfer recovers their lineages, with accuracy rising from 19.1% to 70.5% (chance, 17.0%). The main residual confusion, non-malignant epithelial cells assigned to the malignant group, but not the reverse, is consistent with the epithelial origin of the tumors. Together, these results illustrate that EMMA’s multiscale representation captures intrinsic biological organization at the molecular level and preserves it across scales, establishing a foundation for reference-free cross-platform integration. Beyond geometric conservation, this rotational invariance provides a basis for distinguishing constitutive biological structures from those driven by sample-specific contexts. For each pair among the 55 shared genes across the five datasets, we quantified the median interaction and the median absolute deviation (MAD)-based standard deviation (s.d.), calling a pair stable below the threshold s.d. = 0.088, the analytical interaction noise after alignment (**Methods**). Aggregation of per-gene median interactions and s.d. (**Fig. 5c**) reveals that negatively interacting genes are more stable, whereas positively interacting genes vary (Spearman *ρ* = 0.72). Specifically, lineage-defining structural markers (EPCAM, VWF, ACTA2) and the monocyte and macrophage genes (CD14, CD163, MRC1) interact negatively and stably, reflecting that primary lineage compartments are largely constitutive. In contrast, lymphoid and myeloid-state genes interact positively but variably, reflecting tumor-specific immune composition.

Functional role and lineage identity further separate constitutive from context-dependent interactions (**Fig. 5d**). Identity-gene interactions are weaker and more stable than state-gene interactions. Within-lineage state-gene pairs interact most strongly, particularly within lymphoid populations, whereas cross-lineage identity-gene pairs interact weakly or negatively with s.d. near or below the threshold, implying that spatial segregation of major lineages across datasets and colocalization of lineage-specific functional states are constitutive. Within-lineage identity-gene pairs, although positive on average, vary across datasets, mainly through lymphoid identity genes, suggesting sample-dependent lymphoid aggregate formation. Lymphoid identity genes interact more strongly and variably with myeloid state genes than myeloid identity genes do with lymphoid state genes. This asymmetry is consistent with distinct modes of lymphoid–myeloid interaction, in which macrophage recruitment of effector lymphocytes is conserved across tissues, whereas lymphoid aggregates recruit and remodel myeloid states in response to local stimuli.

The stable pairs form a constitutive interaction network shared across datasets (**Fig. 5e**). Of the 1,485 pairs, 621 (42%) are stable, and 73 of these lie beyond the 5th–95th percentiles of their class (within- or cross-lineage). The 28 strongly positive pairs among them form five subnetworks spanning within-lineage programs and cross-lineage interfaces, revealing constitutive colocalization structures (**Fig. 5f** ). A cytotoxic lymphocyte group (GZMA, GZMK, NKG7, CD8A, PRF1, CCL5) extends into CTLA4 and KLRB1, placing activated cytotoxic effectors and checkpoint or innate-like markers within shared tissue neighborhoods. Separately, an M2-like macrophage group (CD163, MRC1, CD14) connects with CD4, reflecting CD4’s established expression on myeloid cells ^41^. In addition, a myeloid- and protease-associated inflammatory subnetwork centers on CTSG, which bridges a lymphoid–regulatory chain (CSF3–TCL1A–CTSG–FOXP3) with a cytolytic–exhaustion chain (CTSG– GNLY/GZMB–LAG3). The other two are a vascular and angiogenic group linking IL3RA to PECAM1, CLEC14A, and VWF, and a CD86–HAVCR2 immunoregulatory interface.

The remaining 45 stable and strongly negative pairs capture spatial segregation across major tissue boundaries and mutually exclusive immune niches. The endothelial markers CAV1 (7 partners) and VWF (6), together with the epithelial marker EPCAM (5), segregate vascular and epithelial structures from immune and stromal genes and from each other. The macrophage marker CD14 (6) leads the segregation of M2-like markers (CD163, MRC1, CD14, CD68) from mast (KIT) and granulocytic/protease (CSF3, CTSG) markers, as well as lymphoid-follicle (CCR7, CD19) programs. Because CTSG and CSF3 belong to the stable inflammatory subnetwork, their negative interactions with the M2-like subnetwork indicate that segregation between an acute, protease-rich inflammatory niche and a chronic, remodeling M2-like niche is a constitutive feature of tissue architecture.

Among the stable pairs, CLEC14A–IL3RA is one of the strongest positive pairs (+0.89; s.d. 0.069). Although IL3RA is conventionally a plasmacytoid dendritic cell and myeloid marker, it tracks endothelial genes (CLEC14A: +0.89; VWF: +0.85; PECAM1: +0.77), avoids epithelial (EPCAM: −0.17), immune (PTPRC: −0.24), and tumor (ERBB2: −0.24) markers, and pairs more strongly with the tumor endothelial marker CLEC14A ^42,43^ than with VWF in every dataset (mean difference +0.028, s.d. 0.014; paired *t* = 4.39, two-sided *P* = 0.012). Together with known roles for IL-3 signaling in blood vessel survival and co-expression with ACVRL1 ^42,44^, this pattern leads us to hypothesize a tumor-specific endothelial program. Additionally, CAV1–IGF1 is one of the strongest negative pairs (−0.26; s.d. 0.035). Although CAV1 and IGF1 map broadly to endothelial and fibroblastic cells, both are expressed in fibroblasts in all five datasets. Because stromal CAV1 loss accompanies fibroblast activation ^45^ and activated fibroblasts supply IGF1, we hypothesize that the two genes mark distinct fibroblast activation states. While CAV1 regulates IGF-1 receptor signaling ^46,47^ and extracellular IGFBP deposition ^48^, their spatial anti-correlation in tumor tissue has not, to our knowledge, been reported.

In summary, using the geometrical invariance of the multiscale representation, the framework systematically separates constitutive structures from context-dependent compartments, recovering established organizational motifs and identifying under-reported gene-pair associations.

## 3 Discussion

While spatial transcriptomics has advanced in resolution and throughput and computational methods have rapidly evolved, standard data analysis remains largely disconnected from the theoretical search for the principles governing tissue architecture. EMMA explicitly bridges this gap by formalizing spatial transcriptomics through a single probabilistic model that embeds expressed genes, transcripts, cells, cell types, and gene modules into a shared representation space, mapping biological relationships to geometric relationships with an energetic interpretation. As a result, analysis steps (transcript analysis, cell-type clustering, marker discovery, and gene module identification) that previously required independent, task-specific tools become internally consistent components of this interpretable model. EMMA thus performs core ST analysis tasks across diverse measurement platforms without dataset-specific parameter tuning or external or spatial priors such as auxiliary staining images, predefined cell boundaries, or label information. Because these components rely on the shared geometric measure (the effective interaction) of the single representation, downstream outputs relate directly to one another rather than through post-hoc interpretation.

EMMA’s multiscale representation and energetic interpretation introduce both analytical advantages and new theoretical questions for spatial transcriptomics. First, the energy-based model characterizes the spatial pattern of gene expression in terms of local and global interactions, capturing spatial confinement and tissue-wide promotion as energetic favorability. By directly quantifying how and where a gene’s spatial preference manifests, EMMA’s microscopic description redefines spatially variable genes (SVGs) along two continuous energetic axes, complementing standard statistical tests against a null model of uniform expression. Extending this formulation beyond the molecular level or refining the single-vector representation to a distributional embedding represents a promising future direction.

Second, the local correlation landscape connects transcriptional coherence to the dynamics of transcript transport beyond static depictions, introducing a phase field of cellular occupancy. While the phase-field interpretation makes transcript assignment conceptually tractable, establishing its rigorous physical basis is an important direction for future work. In particular, we expect that more direct analysis from a phase-field perspective will improve transcript assignment resolution in sequencing-based assays, while revealing the role of cellular morphology in tissue architecture. Relatedly, although a drift-diffusion process along the correlation landscape’s gradient effectively guides the transcript assignment, whether it reflects the physical mRNA localization and transport or serves solely as an empirically effective heuristic remains an open question.

Third, leveraging geometric relationships within the unified representation resolves cell identities, gene roles, and cross-scale interactions within a single probabilistic model. Because these embeddings encode spatial neighborhood context alongside expression, querying gene modules against cells or cell types distinguishes spatial niche co-localization from cell-intrinsic co-expression without explicit spatial joins. As illustrated by macrophage activation polarization, this enables exploratory searches for context-dependent remodeling programs, such as patient- or microenvironment-specific immune–stromal states, that could help identify candidate biomarkers or therapeutic targets. Nevertheless, the current multiscale representation could benefit from further refinement in distinguishing spatial colocalization and expression similarity at the cellular or larger scales.

Fourth, the conserved geometry opens new opportunities for cross-dataset analysis. Because independently fitted representation spaces align via rotations alone without batch correction or non-linear deformations while preserving relative geometry across samples, cross-dataset interaction variance becomes a direct quantitative readout. This variance separates constitutive motifs, including the spatial segregation of primary lineages and core within-lineage colocalization, from context-dependent interactions, such as myeloid–lymphoid interactions. Clinically, quantifying these deviations offers a principled route to stratify tumor microenvironments and generate testable biological hypotheses. However, broader validation beyond the three tumor types and five datasets analyzed here is needed to establish generality.

Beyond extending empirical reach, EMMA’s conceptual grounding invites further theoretical development, potentially deepening connections between systems biology and statistical mechanics. The form-preserving coarse-graining of EMMA’s Hamiltonian together with correlations that persist beyond the cellular scale (**Extended Data Fig. 1d**), suggests self-similarity within tissue architecture and scaling laws present in tissue organization. Identifying which biological signals persist to larger scales, and how they in turn shape the multiscale architecture, remains an open question. Similarly, the local correlation landscape, which is analogous to spin-magnetization coupling, probes how spatial context perturbs local transcriptional states. Finally, whereas prior embedding approaches ^6–11^ each target an isolated analytical task, EMMA unifies these views as consequences of a single energy-based model aligned with Waddington’s landscape ^49^. Directly testing this energetic framing of molecular and cellular identities as basins of attraction or metastable states by investigating whether the stability of, and transitions between, these metastable states track phenotypic transitions would further solidify the framework’s theoretical foundation.

## 4 Methods

This section summarizes the model, the computational pipeline, and the analyses. Full derivations and algorithmic details will be provided with the published version.

### 4.1 The energy-based model

We model the spatial distribution of transcripts as a statistical system where the observed gene identity at each location is determined by effective interactions with its local neighborhood and the global tissue context. Each gene *j* is represented by a *d*-dimensional unit vector ***σ****_j_*. For a tissue configuration A on the spatial neighborhood graph *G* = (*V, E*) of transcripts, *P* (A) ∝ *e^−H^*^(^*^A^*^)^ with the microscopic Hamiltonian

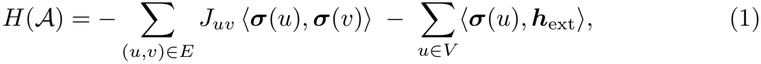

where ***σ***(*u*) is the vector of the gene observed at transcript *u*, *J_uv_* is the local coupling, and ***h***_ext_ is the global tissue context. Under the mean-field approximation ^24,30^, the single-site distribution at each transcript is a von Mises–Fisher (vMF) distribution, whose mean direction is the transcript context ***s****_u_*.

Block-spin coarse-graining ^30^ over internally coherent domains approximately retains the functional form of the Hamiltonian, so the contexts of cells and larger domains share the same representation space. The interaction between any two biological entities is the inner product of their unit vectors, bounded in [−1, 1]. For the energetic favorability of gene *j* (**Fig. 1b**, **Extended Data Fig. 1b**), the global interaction is its interaction with the tissue context, and the local interaction is its mean interaction with the contexts of the transcripts expressing it. The local correlation landscape is

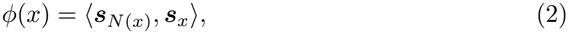

where ***s****_N_*_(*x*)_ is the coarse context computed over the neighborhood *N* (*x*) of *x*.

### 4.2 Overview of EMMA computational pipeline

The EMMA computational pipeline consists of three main stages: data preprocessing, transcript assignment, and downstream analyses. All datasets were run with a single parameter set, including embedding dimension *d* = 64 and maximum neighbor distance *r*_max_ = 5 *µ*m.

In the preprocessing stage, EMMA computes the local gene expression densities from a spatial proximity graph of transcripts, infers the gene, transcript context, and global context vectors, and computes the value and spatial derivatives of the local correlation landscape.

In the transcript assignment stage, a persistence-aware graph-based mode-seeking algorithm on the local correlation landscape partitions the transcripts into candidate cellular domains. For each candidate domain, we estimate its context vector and the coordinate of its cellular origin. The assignment likelihood of a transcript to a candidate domain is the product of a generation likelihood, a vMF distribution around the domain’s context, and a transport likelihood, a drift-diffusion process from the cellular origin along the descending gradient of the landscape. The initial assignment is refined iteratively using a community detection algorithm inspired by the Louvain method ^50,51^, which optimizes a quality function that incorporates both the assignment likelihoods and the spatial connectivity of transcripts. Finally, low-quality clusters and ambiguously assigned transcripts are filtered out. In the image-assisted mode, assignment likelihoods are also computed for the cells identified through image-based segmentation, and the affinity between two transcripts is the product of their image-free and image-assisted affinities.

In the downstream analysis stage, cell types and gene modules are identified by fitting a mixture of vMF distributions ^52,53^ to the cell contexts and to the gene vectors, respectively. The mean direction of each cluster defines the signature vector of the cell type or gene module.

### 4.3 Analysis of the correlation landscape

For visualization (**Fig. 1d**), *ϕ* was smoothed with a Gaussian kernel (s.d. 0.8 *µ*m). For the boundary-distance profiles (**Fig. 1e**), a random 10% of reference cells was sampled per dataset, and each transcript within 2 *r*_cell_ of a sampled cell was assigned its signed distance to that cell’s boundary, with *r*_cell_ the radius of the circle of equal area. The background is the median beyond 1.5 *r*_cell_, and the valley depth is the background minus the fitted minimum of the *ϕ* profile.

For the radial distribution (**Extended Data Fig. 1d**), the correlation of a transcript pair is the inner product of their context vectors. Each dataset was fitted with

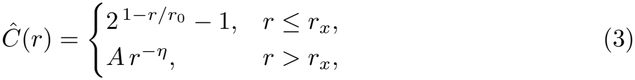

where *r*_0_ is the effective domain diameter, *r_x_* the crossover distance, *η* the decay exponent, and *A* ensures continuity at *r_x_*.

### 4.4 Benchmarks for transcript assignment

We compared EMMA with the reference segmentation provided by each platform, Baysor ^19^ (v0.7.1), and Proseg ^21^ (v3.0.11). Baysor was run without prior segmentation using a single configuration for all datasets, and Proseg with its platform presets and default parameters, starting from the vendor segmentation. Normalized mutual information (NMI) and adjusted Rand index (ARI) are computed on the transcripts assigned by both compared methods, and the Jaccard index is the number of transcripts assigned by both methods over the number assigned by either.

The cell–transcript interaction of a cell is the mean inner product between its context and the contexts of its assigned transcripts. Its win rate is the probability that a cell of the method exceeds a reference cell. For disputed regions, each matched method–reference cell pair is partitioned into the transcripts assigned by both (consensus) and by only one (disputed). Disputed transcripts were scored by their context similarity and expression correlation with the consensus, and the mean score of the method’s disputed transcripts was converted to a *Z*-score against random same-sized subsets of all disputed transcripts of the pair. The win rate is the fraction of pairs with *Z >* 0. Ties count as one half in both win rates. Transcript contexts estimated by EMMA were used for all methods.

### 4.5 Multiscale interaction analyses

#### Marker genes

For each cell type, the interactions between its signature and the gene vectors, scaled by the concentration of the cluster, give an abundance score, relative to all other genes, and a specificity score, relative to the mean over all other clusters. Intrinsic markers of a cluster rank among its 20 most specific genes and are significant in either score (*P <* 0.05; specificity with Benjamini–Hochberg correction). For the comparison with the Wilcoxon rank-sum test (Scanpy ^37^; **Fig. 3e**), the top-8 genes of EMMA are those with the highest specificity score. Background genes are mitochondrial, ribosomal protein, housekeeping (ACTB, GAPDH, TMSB4X, FTH1, B2M, HLA-A, HLA-B, HLA-C), and ambient (MALAT1, NEAT1) genes.

### Hypoxic severity

The hypoxic severity of a malignant cluster is the mean interaction of its cell-type signature with eight hypoxia-response genes (CDKN1A, PGF, ACKR3, VEGFA, ATF3, FOS, EGFR, PTGS2). They were selected from four hypoxia gene sets as the intrinsic markers most widely shared among the eight hypoxic clusters: HALLMARK_HYPOXIA ^54^ and SEMENZA_HIF1_TARGETS ^55^ from MSigDB ^56^, GO:0001666 ^57,58^, and the hypoxia meta-program of Gavish et al. ^59^

### Macrophage polarization

We analyzed the 10,902 macrophages of the three types interacting positively with M11 (C15–C17). The activation state of each macrophage is given by its interactions with M08, M09, and M10, centered by their three-module mean and scaled by their root-mean-square deviation across all macrophages (*z*-score). The enrichment of a recruitment site is the log_2_-fold density of its cells among the macrophage’s 256 nearest neighbors, relative to the mean over all macrophages. Macrophages without the site among their neighbors were excluded.

### 4.6 Cross-dataset analyses

Representation spaces were aligned by Procrustes rotation ^60^, estimated for each dataset pair from the vectors of their shared genes (94–908 genes), and the pairwise rotations were combined into one rotation per dataset using the leading eigenvectors of the block matrix of pairwise rotations. For the lineage label transfer (**Fig. 5b**), each cell of the held-out dataset takes the lineage of its closest cell among the other four datasets.

The gene–gene interaction analyses use the 55 genes shared by all five datasets, each assigned to a lineage and a role (identity or state) from established marker biology. The stability statistics are computed from the within-dataset interactions, which require no alignment. The stability threshold is the s.d. expected from isotropic noise in the gene vectors, 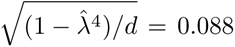, where *λ̂*^2^ = 0.71 is the mean same-gene cosine similarity across dataset pairs after alignment. For the comparison of gene pairs by role (**Fig. 5d**), the identity and state labels were permuted among the genes of each lineage (2,000 permutations).

### 4.7 AI-assisted data annotation and code refactoring

Cell-type clusters and spatial gene modules were annotated with the assistance of an LLM (Anthropic Claude), with manual review and verification. In addition, we used LLM assistance during software development to refactor analysis code to improve memory footprint and parallel computation, and the figure-generation code for visual clarity. We reviewed and verified all code changes before inclusion.

### 4.8 Data acquisition and preprocessing

All raw spatial transcriptomics datasets analyzed in this study are publicly available and can be accessed from their respective vendor repositories (**Data availability**). Blank and negative control probes were filtered and discarded prior to analysis.

## Data availability

All datasets analyzed in this study are publicly available. No new experimental data were generated.

- **Xenium HLC**: *Preview Data: FFPE Human Lung Cancer with Xenium Multimodal Cell Segmentation, 10x Genomics* (https://www.10xgenomics.com/datasets/preview-data-ffpe-human-lung-cancer-with-xenium-multimodal-cell-segmentation-1-standard).
- **Xenium HBC**: *Xenium In Situ Preview Data, Human Breast, replicate 1, 10x Genomics* ^31^ (https://www.10xgenomics.com/products/xenium-in-situ/preview-dataset-human-breast; Gene Expression Omnibus GSM7780153).
- **CosMx HLC**: *CosMx SMI non-small cell lung cancer FFPE dataset, sample Lung5_Rep1, NanoString* (now Bruker Spatial Biology) ^32^ (https://brukerspatialbiology.com/products/cosmx-spatial-molecular-imager/ffpe-dataset/nsclc-ffpe-dataset/).
- **MERSCOPE HLC**: *MERSCOPE FFPE Human Immuno-Oncology Data Release, Human Lung Cancer Patient 1, Vizgen* (https://vizgen.com/data-release-program/).
- **Visium HD CRC**: *Visium HD Spatial Gene Expression Library, Human Colorectal Cancer (FFPE), 10x Genomics* ^35^, 2 *µ*m bins (https://www.10xgenomics.com/datasets/visium-hd-cytassist-gene-expression-libraries-of-human-crc).

The EMMA results of the five datasets and the derived tables plotted in the figures will be made publicly available at Zenodo upon publication.

## Code availability

EMMA and the code to reproduce the analyses and figures will be made publicly available under the MIT license upon publication.

## Use of AI tools

During manuscript preparation, the authors used Google Gemini and Anthropic Claude to draft and edit text for clarity and readability. AI-assisted data annotation and code refactoring are detailed in the Methods section. The authors carefully reviewed and edited all outputs and take full responsibility for the content of this publication.

## Acknowledgements

We thank Mark Crovella and members of the Dries lab for helpful discussions and feedback on the manuscript.

## Author contributions

W.C. conceived the study, developed the theory and the method, implemented the software, performed the analyses, and wrote the manuscript.

R.D. supervised the study, acquired funding, and revised the manuscript. All authors read and approved the final manuscript.

---

**Extended Data Fig. 1.**
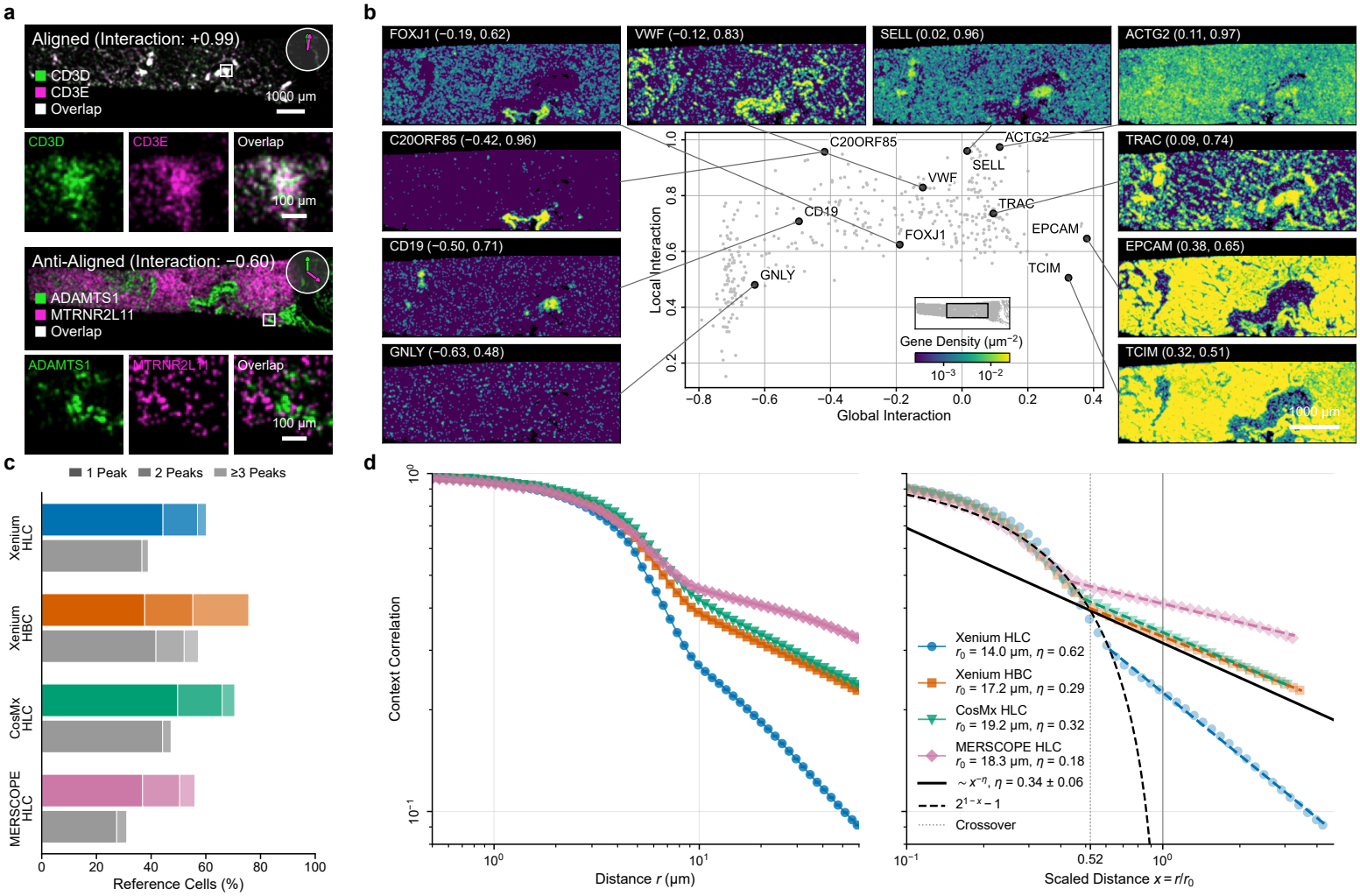
Effective interactions, the energetic favorability of gene proximity, shape transcript-context correlations that resolve individual cells and persist beyond the cellular scale. **(a)** Aligned and anti-aligned gene pairs in the Xenium HLC panel. **Top:** the aligned CD3D and CD3E pair (interaction +0.99) shows extensive spatial overlap. **Bottom:** the anti-aligned ADAMTS1 and MTRNR2L11 pair (interaction *−*0.60) exhibits spatial separation. For each pair, first (green), second (magenta), and their overlap (white, pointwise minimum), **above:** whole-section transcript count maps, Gaussian-smoothed and scaled to each gene’s 99th percentile for visualization, with the window boxed. The arrows (top right) show the alignment of the two gene vectors, the arccosine of their interaction. **Below:** the window showing each gene separately and overlaid. **(b)** Global (*x*-axis) versus local (*y*-axis) interactions across all 377 genes in the Xenium HLC panel (grey), with transcript density maps of 10 selected genes, as in Fig. 1b (**inset**: location of the window). **(c)** Counts of local correlation peaks (colored) and transcript density peaks (grey) per reference cell for the same sampled cells as in Fig. 1e. Bars show the fraction of sampled cells containing one, two (lighter), or three or more (lightest) peaks, defined as transcripts whose value is not exceeded by any neighbor on the transcript graph. **(d)** Radial distribution of correlations between transcript contexts shows regime change at the scale of a single cell. **Left**: Correlation between transcript contexts (inner product) against distance in Xenium HLC, Xenium HBC, CosMx HLC, and MERSCOPE HLC. Each of 32,768 randomly sampled anchor transcripts per dataset is paired with every other transcript within 60 *µ*m (3D distance). Pairs are binned by distance, showing the mean correlation of each bin at its geometric mean distance (error bars, s.e.m.). **Right**: The same correlations plotted against scaled distance *x* = *r/r*_0_, where *r*_0_ is the effective domain diameter (**Methods**). In scaled distance, the four datasets collapse onto a common exponential decay at the scale of a single cell (dashed black line; its zero at *r* = *r*_0_, solid gray line). Beyond the crossover *r_x_* (8.0–9.4 *µ*m), the correlation decays slowly, approximating a power law ∝ *x^−η^* (dashed lines colored by dataset; *η* = 0.18–0.62). Each dataset’s fitted *r*_0_ and *η* are in the key. A joint tail fit gives *η* = 0.34 *±* 0.06 (solid black line; bootstrap s.d.), meeting the exponential decay regime at *x* = 0.52 (dotted gray line). The characteristic distances, derived from transcript contexts alone without any cell segmentation, capture the scale of a typical cell (*r̄*_cell_ *≈* 5 *µ*m, the mean distance of a cell’s transcripts from its center), with the crossover at its radius and *r*_0_ at its diameter (*r_x_ ≈* 1.5 *r̄*_cell_ and *r*_0_ *≈* 3 *r̄*_cell_, as the average distance from a unit disk’s center to a random interior point is 2*/*3).

**Extended Data Fig. 2.**
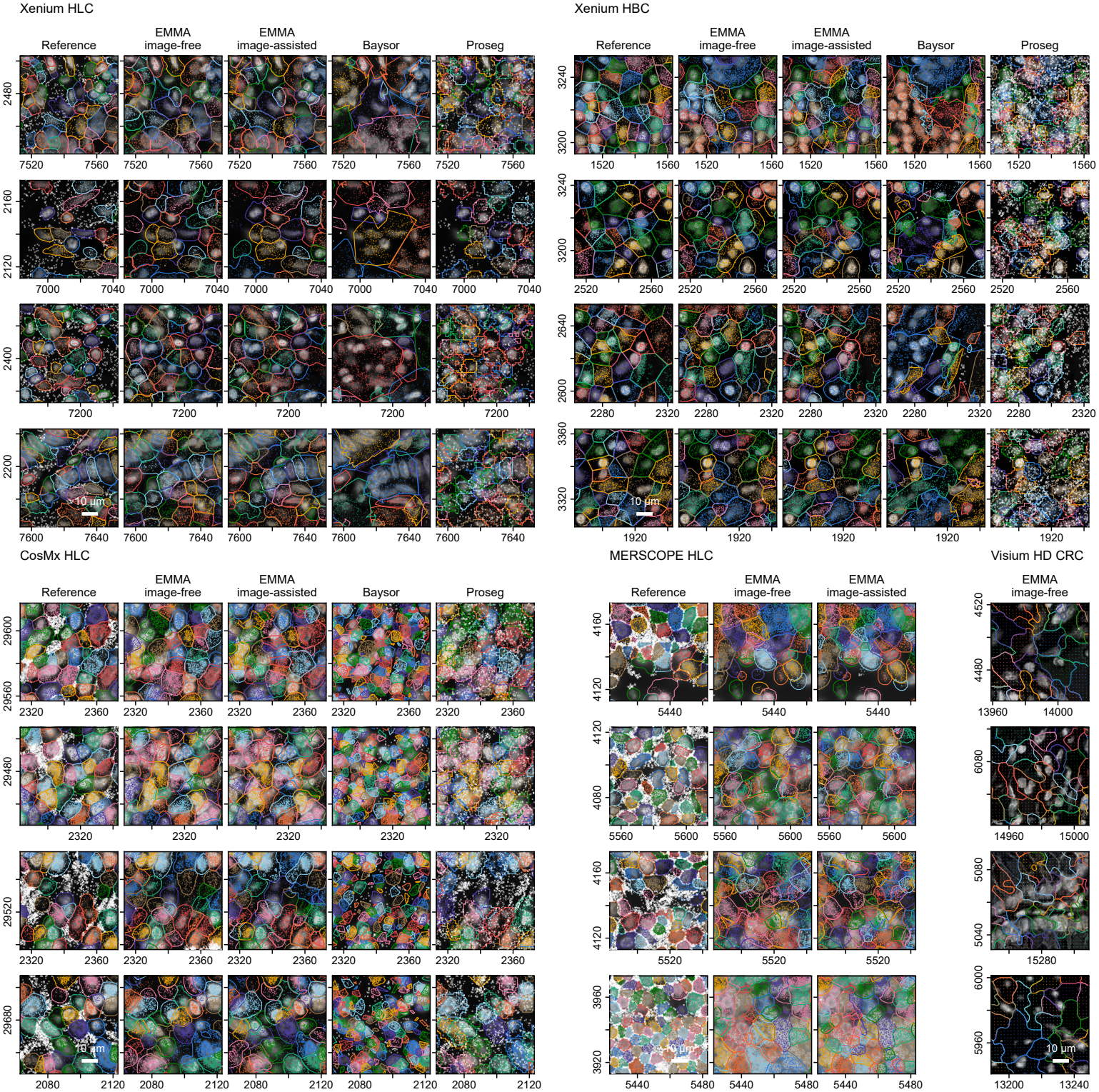
Transcript assignment by the benchmarked methods in additional windows of the five datasets. For each dataset, four 60 *µ*m windows (rows) compare reference (vendor) segmentation, image-free EMMA, image-assisted EMMA, Baysor, and Proseg (columns), as in Fig. 2a. Transcripts are colored by assigned cell (white crosses, unassigned) over DAPI with cell boundaries; within each row, cell colors are matched to the image-free EMMA cells. EMMA outlines depict horizontal sections at the window’s median transcript depth, whereas the other outlines show each method’s polygons. MERSCOPE HLC lacks Baysor and Proseg runs. Visium HD CRC, outside the benchmark, shows image-free EMMA (2 *µ*m bins) over the hematoxylin channel of its H&E image.

**Extended Data Fig. 3.**
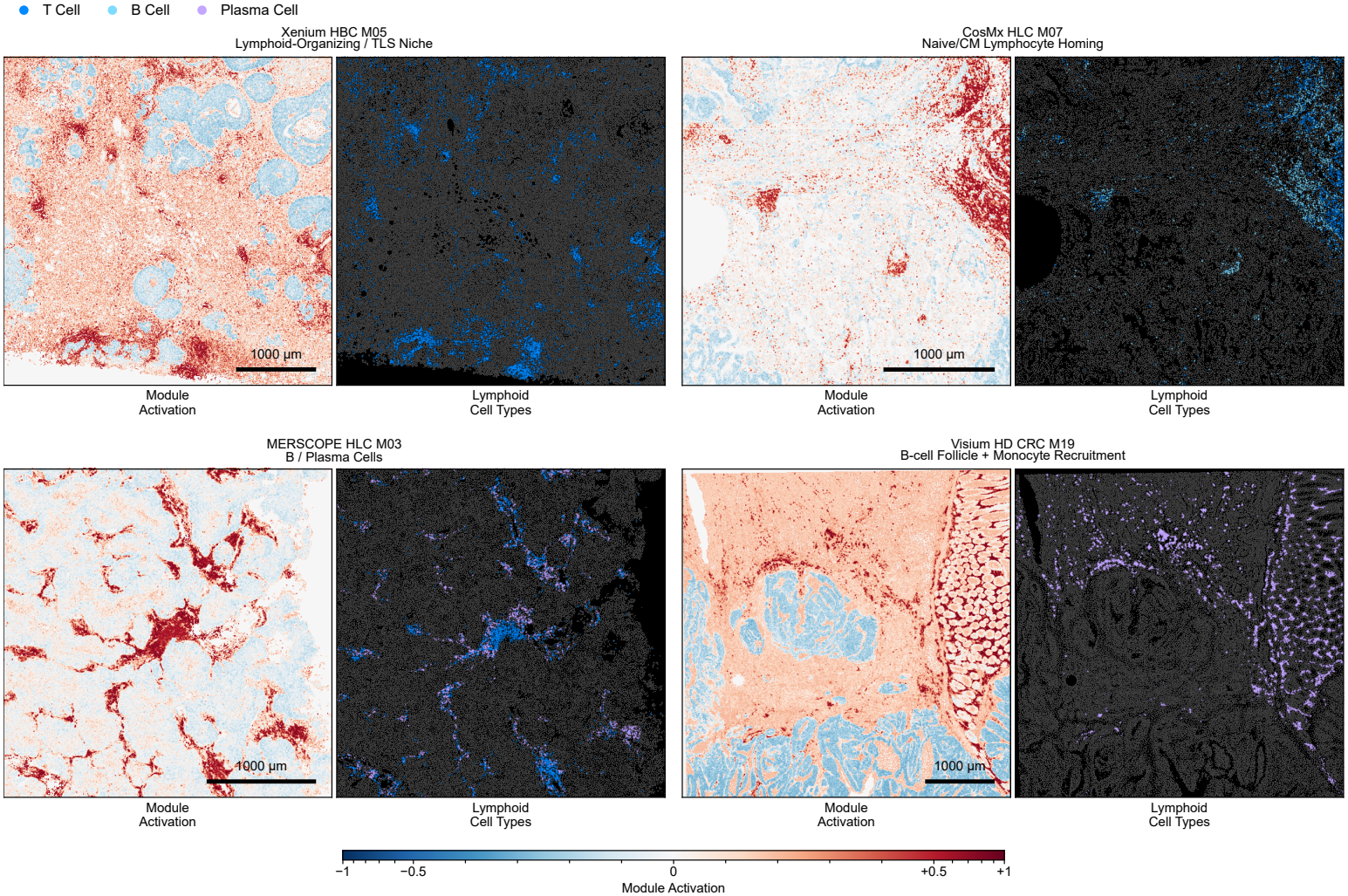
TLS or organized-immunity modules across diverse platforms. Module IDs as in the **Supplementary Figs. 2–5**. For each dataset, **left:** module activation map; **right:** spatial map of EMMA immune cell types with module interaction at least 0.6 (all lymphoid), colored by lineage (T cells: blue; B cells: light blue; plasma cells: lavender; other cells: grey), showing Xenium HBC M05 Lymphoid-Organizing / TLS Niche (T cells: +0.65), CosMx HLC M07 Naive/CM Lymphocyte Homing (T cells: +0.70; B cells: +0.69), MERSCOPE HLC M03 B / Plasma Cells (plasma cells: +0.89; T cells: +0.65), and Visium HD CRC M19 B-cell Follicle + Monocyte Recruitment (two plasma-cell clusters: +0.85 and +0.62). Independently derived gene modules and cell types correspond closely across the full dataset, generalizing Fig. 4(b).

**Extended Data Fig. 4.**
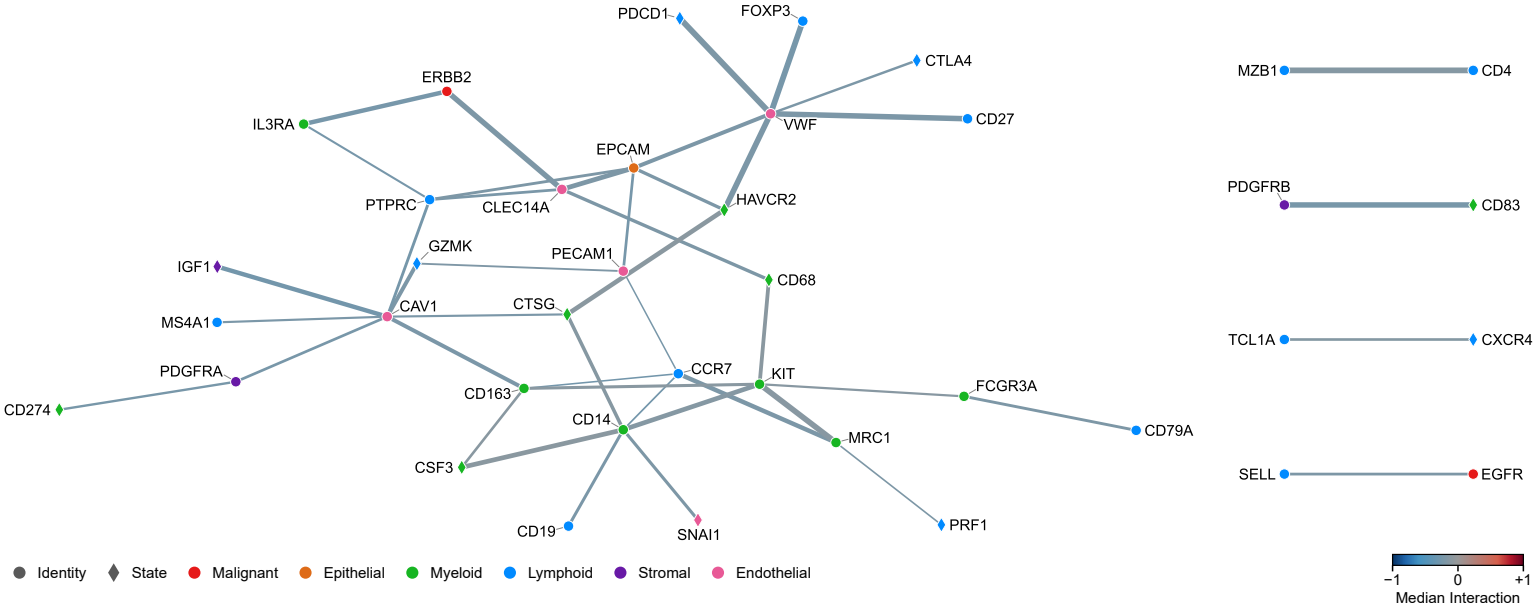
Full negative subnetworks of stable gene pairs. All 45 stable pairs with extreme negative interactions among the 55 shared genes (Fig. 5e, f ; MAD-based s.d. below the stability threshold of 0.088 and median interaction below the 5th percentile of within-lineage (-0.10) or cross-lineage (-0.18) pairs), forming five connected components. **Left**: the largest component (31 genes, 41 pairs), with hubs at CAV1 (7 partners), CD14 and VWF (6 each), and EPCAM and KIT (5 each). All 9 within-lineage pairs of the largest component are myeloid genes. **Right**: the four remaining pairs, MZB1–CD4, PDGFRB–CD83, TCL1A–CXCR4, and SELL–EGFR. Edges are colored by median interaction and sized by stability, as in Fig. 5e. Genes are colored by lineage (identity genes: circles; state genes: diamonds).

**Extended Data Table 1.** Transcript assignment benchmark and computational cost.

|  |  | Cellular Yield |  | Cell Size Fidelity (Median, Cohen's *d*) |  |  | Reference Concordance |  |  | Biological Coherence (Win Rate, %) |  |  | Computation |  |
| Dataset | Method | Number of Cells | Transcripts Assigned (%) | Number of Transcripts | Number of Unique Genes | Mean Radius of Cells (µm) | Assignment Jaccard | NMI | ARI | Cell-Transcript Interaction | Context (Disputed) | Expression (Disputed) | Run Time (h:mm) | Peak Memory (GiB) |
|---|---|---|---|---|---|---|---|---|---|---|---|---|---|---|
| **Xenium HLC** | Reference | 161,993 | 86.6 | 53 | 31 | 3.46 | – | – | – | – | – | – | – | – |
| 12,140,711 Transcripts | EMMA (free) | 157,016 | 97.9 | 63 (+0.20) | 35 (+0.18) | 3.68 (+0.10) | 0.88 | 0.93 | 0.47 | 51 | 76 | 64 | 0:26 | 53 |
|  | EMMA (assist) | 137,306 | 97.8 | 74 (+0.42) | 40 (+0.51) | 4.03 (+0.47) | 0.87 | 0.97 | 0.77 | 43 | 63 | 54 | 0:25 | 62 |
|  | Baysor | 33,230 | 98.5 | 129 (+1.44) | 57 (+1.43) | 5.84 (+1.61) | 0.87 | 0.88 | 0.17 | 36 | 42 | 49 | 2:34 | 42 |
|  | Proseg | 154,827 | 80.2 | 52 (−0.04) | 27 (−0.30) | 4.47 (+0.78) | 0.74 | 0.92 | 0.58 | 35 | 4 | 4 | 1:11 | 9 |
| **Xenium HBC** | Reference | 166,533 | 93.4 | 206 | 73 | 4.67 | – | – | – | – | – | – | – | – |
| 42,433,535 Transcripts | EMMA (free) | 345,538 | 98.8 | 66 (−0.80) | 35 (−1.07) | 3.58 (−0.90) | 0.93 | 0.92 | 0.42 | 76 | 77 | 64 | 3:21 | 157 |
|  | EMMA (assist) | 163,146 | 98.3 | 233 (+0.11) | 75 (+0.20) | 4.84 (+0.28) | 0.93 | 0.94 | 0.61 | 49 | 39 | 40 | 3:11 | 206 |
|  | Baysor | 120,223 | 98.4 | 78 (+0.20) | 39 (−0.44) | 3.88 (+0.12) | 0.93 | 0.89 | 0.19 | 60 | 75 | 79 | 9:00 | 138 |
|  | Proseg | 165,183 | 62.3 | 126 (−0.55) | 46 (−1.13) | 4.69 (−0.06) | 0.66 | 0.93 | 0.64 | 55 | 11 | 11 | 2:02 | 17 |
| **CosMx HLC** | Reference | 100,146 | 81.6 | 248 | 119 | 3.97 | – | – | – | – | – | – | – | – |
| 37,138,747 Transcripts | EMMA (free) | 123,777 | 97.8 | 182 (−0.03) | 91 (−0.15) | 3.71 (−0.11) | 0.81 | 0.92 | 0.44 | 67 | 65 | 57 | 4:17 | 182 |
|  | EMMA (assist) | 134,224 | 98.7 | 226 (−0.13) | 112 (−0.13) | 4.01 (−0.02) | 0.82 | 0.94 | 0.62 | 57 | 51 | 47 | 4:30 | 227 |
|  | Baysor | 548,122 | 98.3 | 43 (−2.16) | 29 (−2.33) | 2.23 (−2.77) | 0.82 | 0.92 | 0.33 | 90 | 90 | 93 | 7:51 | 211 |
|  | Proseg | 91,878 | 86.0 | 265 (+0.17) | 115 (−0.01) | 4.70 (+0.74) | 0.76 | 0.93 | 0.66 | 37 | 7 | 3 | 2:32 | 15 |
| **MERSCOPE HLC** | Reference | 212,966 | 73.2 | 186 | 74 | 4.06 | – | – | – | – | – | – | – | – |
| 78,444,689 Transcripts | EMMA (free) | 218,960 | 98.3 | 279 (+0.29) | 90 (+0.35) | 4.39 (+0.19) | 0.73 | 0.91 | 0.40 | 55 | 68 | 56 | 9:43 | 370 |
|  | EMMA (assist) | 302,518 | 98.6 | 202 (−0.06) | 75 (−0.01) | 4.00 (−0.19) | 0.73 | 0.94 | 0.59 | 61 | 74 | 60 | 9:27 | 366 |
| **Visium HD CRC** | EMMA (free) | 161,804 | 96.2 | 44 | 928 | 8.73 | – | – | – | – | – | – | 1:58 | 142 |
| 8,255,843 Bins (2 µm) |  |  |  |  |  |  |  |  |  |  |  |  |  |  |

Image-free and image-assisted EMMA, Baysor, and Proseg are compared with the reference (vendor) segmentation. Cell sizes are medians over cells, with Cohen's *d* relative to the reference in parentheses. Jaccard index, normalized mutual information (NMI), and adjusted Rand index (ARI) measure the agreement of transcript assignment with the reference. Win rates above 50% indicate higher coherence than the reference (**Methods**). Run time and peak memory were measured with eight worker threads, and the run time of EMMA includes preprocessing but not UMAP or cell boundary estimation. MERSCOPE HLC lacks Baysor and Proseg runs because neither could be run to completion when the benchmark was performed. Visium HD CRC has no reference segmentation and was run with image-free EMMA only, treating each 2 µm bin as a transcript. Its peak memory also covers UMAP and cell boundary estimation.

